# Functional Characterization of the Human and Mouse Genome

**DOI:** 10.64898/2026.12.23.776256

**Authors:** Kuei-Yueh Ko, Dustin Shigaki, Benjamin Skubi, Junke Zhang, Jin Woo Oh, Revathy Venukuttan, Alex Barrera, ENCODE Functional Characterization Center, John T. Lis, Haiyuan Yu, Michael A. Beer, Timothy E. Reddy, Galip Gürkan Yardımcı, Keith Siklenka

## Abstract

Gene regulatory elements control patterns of gene expression across the human body. Chromatin accessibility and transcription factor occupancy mark millions of putative regulatory elements; however, determining which elements are functional requires direct testing via reporter assays and perturbation screens. Here, as part of the ENCODE Functional Characterization Center, we present 166 reporter and 135 CRISPR based functional assays across diverse cell lines and states to catalogue cis-regulatory activity in the human and mouse genomes. In total, we identify 406,818 functionally active elements strongly enriched at DNase hypersensitive sites. Comparing seven modalities of functional characterization assay in K562 cells, we show reporter assays primarily reflect DNA sequence, whereas CRISPR screens depend on cell-type-specific chromatin state. Distinct assay designs detect separate regulatory subclasses, and through integrating them we establish a consensus set of 33,953 regulatory elements. Finally, we show that functionally active elements can physically interact with promoters in the absence of local CTCF and cohesin binding. Together, these results define the distinct sequence and chromatin features captured by each assay, relate enhancer subclasses and 3D architecture to regulatory activity, and establish a reference benchmark to design and interpet future functional genomic studies.

## Introduction

The human genome encodes millions of candidate cis-regulatory elements.^1–4^ Many efforts including ENCODE have systematically characterized regulatory elements via genome-wide maps of chromatin accessibility, histone modifications, and transcription factor occupancy across hundreds of human and mouse cell and tissue types. Several assays have been developed to then measure the potential function of those candidate regulatory elements. Reporter assays test whether DNA sequences, isolated from their endogenous genomic context influence the transcription of a nearby gene^5,6^. Meanwhile, CRISPR-based perturbational studies test whether changing the DNA sequence or chromatin state of a candidate gene regulatory element in the genome alters downstream gene expression or cellular phenotypes^7–10^. While many variants of both of those approaches are commonly used, they are typically applied independently. As a result, it remains unclear how results from the different assays compare, and how to resolve contradictory results between assays.^11,12^

Here, we report results from a multi-institutional collaborative effort to functionally characterize humans and mouse regulatory element activity using diverse high-throughput reporter and CRISPR perturbation assays. This effort cataloged tens of thousands of active gene regulatory elements across 39 human and mouse cell types and tissues. Overall, elements with functional regulatory activity correspond closely with chromatin accessibility in the genome. We find that reporter assays model regulatory potential of accessible chromatin, whereas activity in CRISPR screens reflects additional constraints due to chromatin states and long-range promoter interactions. We further identified distinct subclasses of enhancers and repressive elements, and show that different functional characterization assays preferentially detect activity at some of those subclasses. Together, these results reveal that reporter assays and perturbational screens distinguish the sequence and chromatin contexts that contribute to *cis*-regulatory element function, critical for the future design and interpretation of such studies.

## Results

### A Catalogue of Regulatory Activity Measurements in Human and Mouse

To catalog cis-regulatory activity in the human and mouse genomes, the ENCODE Functional Characterization Centers completed 166 high-throughput reporter assays and 135 CRISPR/Cas9 screens, totalling 301 experiments across 39 diverse cell types and tissues (29 human, 10 mouse) (Fig. 1a,b; Box 1). The final Functional Characterization Index (FCI) comprises 2.6 billion tested DNA fragments and 2.4 million CRISPR perturbations. In the human genome, genome-wide assays test 2.80 Gb with at least 5 fragments per basepair, including 5.31 million (99.7%) DNase I hypersensitive sites (DHSs) of the ENCODE Atlas of Human Regulatory DNA^13^ and 2.32 million (98.7%) cCREs from ENCODE SCREEN^1^ (Supplementary Table 1). Targeted human assays spanned 273.0 Mb (9.3%) of the genome, encompassing 927,314 million (17.4%) Atlas DHSs, and 667,547 (28.4%) cCREs. In the mouse, targeted designs assayed 135.8 Mb (5.1%) of the genome, including 340,952 (12.9%) Atlas DHSs and 237,910 (25.7%) cCREs. We also completed >300 *in vivo* transgenic reporter assays in the developing mouse embryo^14,15^. Together, we cover 154 Mb with at least 4 functional assays (Fig. 1c), and establish high coverage across multiple modalities at specific coordinated loci such as Myc and Myb (Fig. 1d). Across this resource, we detected 819,950 unique active elements (such as tested sequences and CRISPR targets). Merging overlapping elements yielded 380,763 functionally active genomic regions in the human genome, and 26,055 in the mouse genome, overlapping 739,388 and 83,511 Atlas DHSs, respectively (Supplementary Table 1).

**Figure 1.**
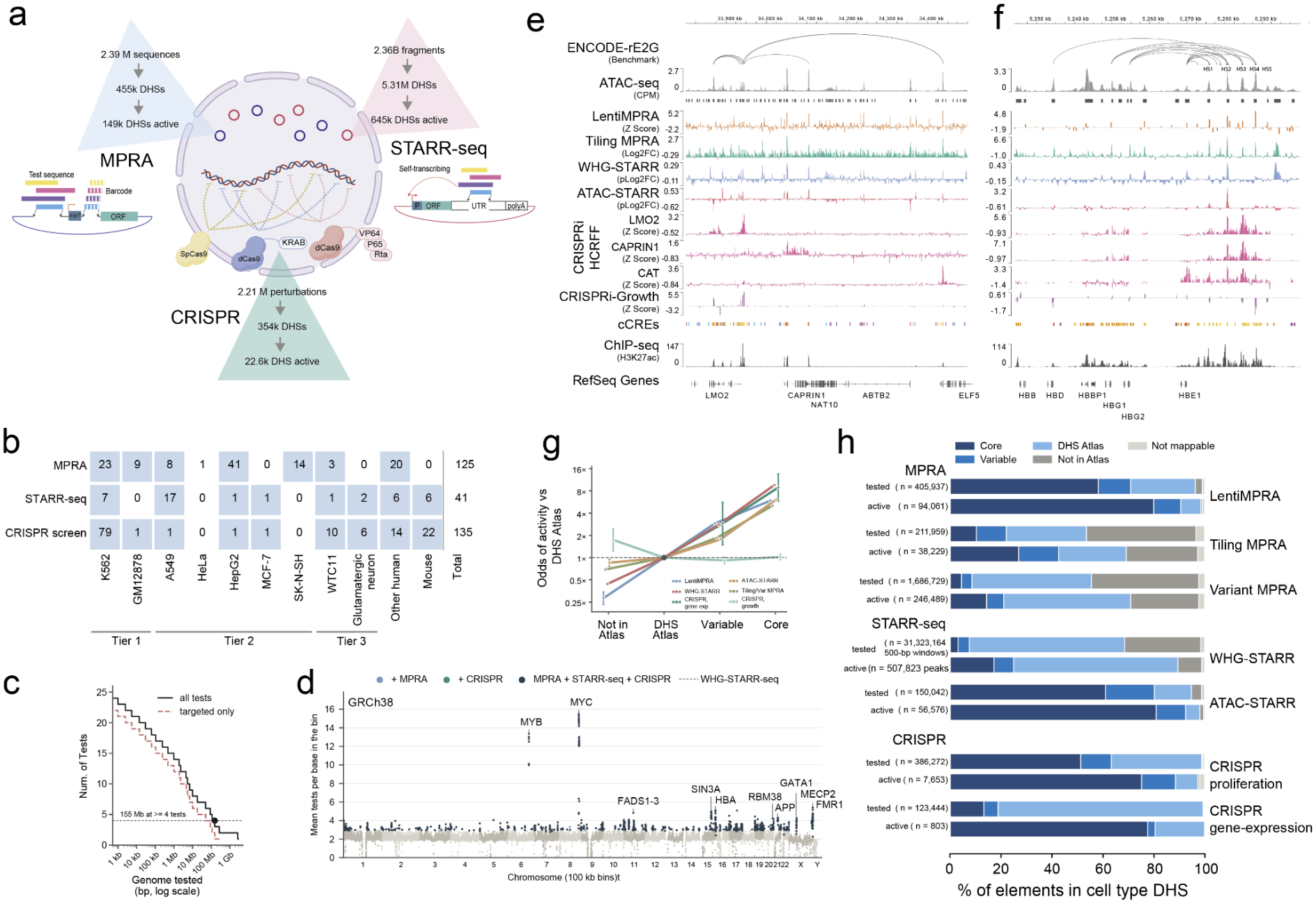
ENCODE4 Functional Characterization Index. **a)** Schematic of major assay archetypes deployed across the FCC including the scale of total DNA sequences, gRNA perturbations, and DHSs tested and active for each. **b)** Total number of functional characterization experiments performed by cell type. **c)** Cumulative coverage plot showing the number of tests per base pair of the human genome (log scale). **d)** Manhattan style plot depicting the total number of unique FCC tests per 100 kb genomic bin in the Human genome, highlighting the coordination around specific loci (MYB, MYC, FADS). **e)** Genome browser plots for LMO2 and **f)** HBE showing ENCODE-E2G benchmark looping interactions, ATAC-seq from K562 ATAC-STARR-seq input DNA, Z-scores or log2 fold change of effect sizes for reporter assays and CRISPR screens, cCRE SCREEN annotations and H3K27ac ChIP-seq. For visualization only, lentiMPRA Z-score was standardized using their negative control sequences. **g)** Odds ratio of activity for tested elements in each DHSs category, relative to elements overlapping Atlas DHSs closed in the element’s cell type. Ratios computed from tested and active elements in (h). Error bars denote 95% CI. **h)** DHS status of elements tested (top bar) and active (bottom bar) in each FCC assay class across human cell types. Each element is classified by its overlap with the DHS Atlas in the cell type where it was measured. WHG-STARR tested = 500-bp genomic windows

#### Box 1: Summary of assays used in this study

**High-throughput Reporter Assay:** High throughput reporter assays are a class of reporter assays where high-throughput sequencing is used to assay the activity of many DNA fragments at once. Two types of high-throughput Reporter Assays used in this study are STARR-seq and MPRA.

**Self-Transcribing Active Regulatory Region Sequencing (STARR-seq):** A High throughput reporter assay where DNA fragments are cloned into the 3’ UTR of a reporter gene. From that position, the fragments can influence the activity of the upstream promoter. Because the fragments are embedded within the reporter gene itself, they control their own transcription into mRNA. As such, regulatory activity is estimated by measuring the abundance of each fragment in the cellular mRNA, and comparing to its abundance in the original plasmid library.

**Whole Genome STARR-seq (WHG-STARR):** A version of STARR-seq where randomly fragmented genomic DNA is used to construct the assay library.
**Assay for Transposase-Accessible Chromatin (ATAC) STARR-seq (ATAC-STARR):** A version of STARR-seq where TN5 transposition is used to isolate DNA in accessible chromatin regions, and those fragments are used to construct the assay library.
**Probe-based capture STARR-seq (CAP-STARR):** STARR-seq where the test fragments are isolated from genomic DNA using capture probes.
**Enhanced STARR-seq (eSTARR-seq):** STARR-seq where PCR amplification is used to isolate fragments of interest.

**Massively Parallel Reporter Assays (MPRA):** A High throughput reporter assay where DNA fragments are cloned upstream of a promoter driving expression of barcoded reporter gene, where the barcode consists of short random DNA sequences. Once the assay library has been constructed, barcodes are linked to test fragments with DNA sequencing. Then, regulatory activity is estimated by measuring the abundance of each barcode in the cellular mRNA.

**Lentiviral Massively Parallel Reporter Assays (LentiMPRA):** A version of MPRA where the plasmids are randomly integrated into the genome using lentivirus. To avoid biases due to where the plasmid integrates, the assay construct is flanked by insulator elements.
**Tiling Massively Parallel Reporter Assays (TilingMPRA):** A version of MPRA where libraries are constructed from synthesized cDNA fragments designed to tile across a target locus with overlapping coordinates.

**Clustered regularly interspaced short palindromic repeats (CRISPR) inhibition (CRISPRi):** Perturbational assays in which candidate regulatory elements in the genome are epigenetically inhibited. To do so, inhibitory protein domains such as the Krüppel-associated box are fused to catalytically inactive CRISPR/Cas9. A short guide RNA (sgRNA) is then used to target the fusion protein to specific genomic sequences.

**CRSPRi-Growth:** CRISPRi screens where the effect on cell proliferation is measured.
CRISPRi with transcription-based readout:
**i) Hybridization Chain Reaction Flow-FISH (CRISPRi-HCRFF):** CRISPRi screens where the effect on the expression of a candidate gene is measured using Hybridization Chain Reaction Flow Fish. In Hybridization Chain Reaction Flow Fish, fluorescent probes are hybridized to the target mRNA and are linearly amplified. Cells are sorted by transcript abundance into high and low expressing bins using flow cytometry, and gRNA recovered from the cells in those bins are counted and compared to estimate effect sizes.
**ii) Prime Flow (CRISPRi-PrimeFlow):** CRISPRi screens where the effect on expression of a candidate gene is measured using the PrimeFlow RNA assay (Thermo cat# 88-18005-204). Like HCR-FF, fluorescent probes are hybridized to target mRNA and linearly amplified. Cells are sorted by transcript abundance into 6 equal bins using flow cytometry, and gRNA recovered from the cells in those bins are counted and compared to estimate effect sizes.

High throughput reporter assays were completed in human and mouse cell lines, *ex vivo* differentiated T cells, patient-derived organoids, and across time courses of drug responses and neuronal differentiation (Fig. 1b). These assays consisted of self-transcribing active regulatory region sequencing (STARR-seq; n = 41 experiments) and massively parallel reporter assay (MPRA; n = 125 experiments). STARR-seq tests DNA sequences cloned into the 3’ UTR of a reporter gene, enabling active fragments to self-transcribe and serve as their own barcodes when aligned to the genome^6,16^. Transcript expression is used to estimate regulatory activity (Fig. 1a). In contrast, MPRAs test DNA sequences cloned upstream of a barcoded reporter gene^17^. DNA sequencing links each test fragment to its barcode, and barcode expression is used to estimate regulatory activity (Fig. 1a).

For STARR-seq, we applied four different library designs. Whole-genome STARR-seq (WHG-STARR) tested libraries consisting of over one billion 70 bp - 1,000 bp genomic DNA fragments in six cancer cell lines, A549 treated with 11 glucocorticoid ligands, and across Ngn2-induced neuronal differentiation of WTC-11 cells (days 1, 7 and 14). The other library designs prioritized candidate regulatory elements by (i) enriching for accessible chromatin via Tn5 transposition (ATAC-STARR), (ii) capturing candidate regulatory elements with DNA probes (CAP-STARR), and (iii) amplifying regions of interest with PCR (eSTARR). With ATAC-STARR, we measured 150,042 open chromatin regions in K562 cells (this study), and 135,152 in five *ex vivo* differentiated mouse CD4+ T cell subsets ^18^. With CAP-STARR, we assayed panels of ∼85,000 regions in patient-derived organoids^19^. Finally, with eSTARR, we measured the activity of ∼800 candidate sequences in K562 cells^20^. In total, STARR-seq identified 298,926 regions with significant regulatory activity in human cells and 26,003 in mouse T cells (Supplementary Table 1)

For MPRA, we used five different library designs: (i) sequences centered at DNase hypersensitive sites^11,21^, (ii) sequences tiled across targeted megabase-scale regions of interest^22,23^, (iii) alleles of GWAS and eQTL variants^24^, (iv) synthetic sequences^23^, and (v) saturation mutagenesis of <1 kb regions to measure the effect of single-nucleotide changes on regulatory activity^24,25^. Together, these libraries contain 2.39 million unique sequences covering 126.7 Mb (4.1%) of the human genome. Using these libraries, we completed MPRAs in 19 cell types (including 3 mouse cell lines) across 125 experiments (Fig. 1b). Among the sequences tested, 213,711 (24.2%) showed significant regulatory activity, corresponding to 157,214 genomic regions after merging overlaps (Supplementary Table 1). We tested 304,278 variants across five cell types and identified 37,249 expression-modulating variants (emVars) with significant allelic difference in regulatory activity in at least one cell type^24^. Finally, saturation mutagenesis of 128 elements containing 136 fine-mapped variants saturated on both alleles, and 8 disease-associated elements identified 13,908 single-nucleotide substitutions with significant effects on enhancer activity among 181,861 tested^24,25^.

For CRISPR-based screens, we employed three library designs: (i) sgRNAs targeting discrete candidate regulatory elements^18,22,26–29^, (ii) unbiased tiling of sgRNA across genomic loci^22,30,31^ and (iii) paired-guide deletion of tiled regions^32^. We measured the effect of each perturbation on target-gene expression (RNA FlowFISH, protein based sorting, or single-cell RNA-seq), on cell proliferation, or on chromatin accessibility (single nucleus ATAC-seq). In human cells, we completed 2.21 million perturbations (2.08 million sgRNAs and 127,830 paired-guide deletions) across 113 screens in 18 cell types. In mouse cells, we made 210,872 perturbations (137,836 sgRNAs and 73,036 paired-guide deletions) across 22 screens in 3 cell types. In total, the FCC completed 2.4 million perturbations across 135 screens in 21 cell types, with over 540,000 of these previously reported by Yao et al. (2024)^26^.

We identified 6,447 human elements with effects on cell proliferation^29,33^ and 751 regulatory elements with effects on gene expression, along with 80 that affected gene expression in mouse cells (Supplementary Table 1). Gene expression screens linked elements to 64 target genes at 27 loci (56 genes at 20 human loci and 8 genes at 7 mouse loci), and we identified at least one functional regulatory element for each of them. Two additional screens tested open chromatin regions across the genome for *cis*- and *trans*-effects with scRNA-seq readouts in K562 cells^28^ or *Il17a* and *Rorc* expression in mouse T helper 17 cells^18^.

### Regulatory Activity Closely Corresponds with Accessible Chromatin

With our functional characterization index, we investigated the extent to which regulatory elements correspond to accessible chromatin by integrating with the ENCODE DHS Atlas^13^. For the human genome, this comprehensive catalogue is a collection of 4,159 DNase-seq samples across 350 distinct cell types and maps 5.33 million DHSs to approximately 1.3 Gb (44%) of the genome. For the mouse genome, which was sampled considerably less (578 samples; 67 cell types), the DHS Atlas contains 2.64 million DHSs mapped to 0.72 Gb of the genome. For six major human cell types, DHSs were further categorized as core (i.e., DHSs represented across multiple samples within one cell type) or variable (i.e., DHSs accessible in at least one sample) (See methods and Boytsov & Abramov et. al.^13^). Across the FCC datasets, we tested 5.31 million (99.7%) of Atlas DHSs with whole genome approaches, and 928,417 (17.4%) with targeted designs. In mouse, targeted assays test 341,959 (12.9%) of Atlas DHSs. While most of our assay designs were structured around established DHS annotations, whole genome and tiling approaches tested activity indiscriminately. Our tiled reporter assay libraries included approximately 30-43% of test sequences falling outside of the central, high-density DHS annotation (median width 77 bp; 1-bp overlap), and 25% when using permissive DHS annotations (median width = 269 bp; Fig. 1h). Other designs test only 2-9% of fragments outside of the DHS Atlas (Fig. 1h).

Among all modalities of functional assay and cell types tested, we report evidence of regulatory activity at 739,388 (13.9%) ENCODE DHS in human cells, and 83,511 (3.1%) in mouse cells (Supplementary Table 1). We identified a strong relationship between regulatory activity and accessible chromatin (Fig. 1g,h; Extended Data Fig. 1a-c). Active elements overlap the DHS Atlas more often than tested ones (87.5% vs 79.3%; 1.4x greater than chance) (Fig 1h). Both WGH-STARR and tilingMPRA activity was strongly enriched for DHSs, although 9.4% of WHG-STARR- and 27% of MPRA-active elements fell outside of the DHS Atlas (Fig. 1h). Similarly, functional sequences from tiled CRISPR screens that used gene expression readouts^22,34^ were largely restricted to accessible chromatin, with 97% falling within a K562 DHS, and 82% in a K562 DHS core (Extended Data Fig. 1a). For all CRISPR gene-expression screens, none of the 178 tested elements outside of the DHS Atlas showed activity. Moreover, in K562 cells, DHSs found active across multiple assay types were enriched for DHS core annotations (Extended Data Fig. 1c-d).

To quantify this enrichment among all active elements, we calculated the odds ratio of being annotated as DHS core, variable or not-in-atlas relative to being an Atlas DHS but not accessible in the tested cell type (Fig. 1g). For all but one assay type, element activity was enriched with increasing magnitude for both variable (1.8-3.1x) and core DHS (5.6-10.4x) annotations respectively. Enrichment at core DHSs was strongest for the unbiased WHG-STARR and tiled CRISPR gene-expression screens (OR 10.4x and 8.3x). Activity from designs enriched for accessible chromatin regions, such as ATAC-STARR and lentiMPRA, was also strongly enriched for core DHSs (6.0x and 5.8x). CRISPR proliferation screens, encompassing both guide-pair deletion and CRISPRi experiments, were not enriched for any DHS class but showed a modest enrichment for off-atlas DHSs (1.59x). Conversely, all reporter assay modalities had ORs below or near 1 for regions outside the DHS Atlas.

We mapped active elements to the DHS Atlas t-SNE used to visualize the cell type category derived from NMF analysis (Extended Data Fig. 1d). In K562, we identify an active set of functional elements enriched for DHSs found in erythrocytes, and prominent signals associated with highly accessible DHSs found across multiple major cell components (Extended Data Fig. 1c). For the non K562 cell-lines, we see similar enrichments for active DHSs across the Atlas, including a strong concentration of epithelial specific DHS (Extended Data Fig. 1e).

Due to the permissive nature of reporter assays, we assessed latent regulatory activity and its relationship to the full DHS Atlas. We identified 158,494 reporter active elements (28.9% of the reporter-active set) are not accessible in the cell type where they were tested, but are core DHS in another cell type. In mouse cells, however, we tested a pooled ATAC-STARR-seq library from five closely related CD4+ T cell subsets in those same cells and measured largely shared regulatory activity at accessible regions despite considerable differences in native chromatin context within the individual subsets^18^.

### Coordinated assessment of regulatory element activity in K562 cells reveals assay specific differences

To understand the advantages and limitations of different functional characterization assays, we systematically compared results across seven high-throughput approaches: MPRA, LentiMPRA, WHG-STARR, ATAC-STARR, CRSPRi-Growth, CRISPRi-HCRFF and CRISPRi-PrimeFlow. We coordinated this effort on the well characterized K562 cell line. As sensitivities varied considerably between high-throughput reporter assays, we reduced analysis-specific effects using a unified processing and analysis pipeline^35^, and restricted comparative analyses to the accessible regions defined by the deeply sequenced K562 ATAC-STARR-seq input library. For CRISPRi, we did not apply unified preprocessing or analysis to the enhancer calls and used those obtained from Yao et al., 2024.^34^, Gschwind et al. 2026^27^, and Klann et al., 2021 bioRxiv v1^29^

With this approach, we identified functional activity at 116,987 enhancer regions overlapping 148,270 DHSs (9.4% of K562 DHSs; Supplementary Table 2). Overall, the unified enhancer pipeline resulted in more conservative estimates of functional activity than lab-specific calls, some of which captured very small effects. WG-STARR-seq identified 79,738 enhancer regions, covering 6.0% of K562 DHS, and ATAC-STARR-seq identified 35,505 enhancer regions, overlapping 17.4% of accessible regions tested. Tiling-MPRA identified 6,017 enhancer active regions, accounting for 11.5% of tested sequence, and lenti-MPRA identified 25,648, overlapping 19.1% of tested regions (Supplementary Table 2).

### Regulatory activity measured at established regulatory elements

We coordinated assays across several well studied genomic loci such as MYC, LMO2, GATA and HBE. We identified strong regulatory effects at multiple known CREs from these regions across all assay modalities. Similarly, regulatory elements in the FADS locus had consistent effects across all reporter assays and CRISPRi screens for gene expression, but more modest effects on CRISPR with cell proliferation. In contrast, enhancers in the β-globin locus control region had variable activity in reporter assays and CRISPR screens on globin expression. Specifically, we evaluated activity at the HS1, HS2, HS3, and HS4 enhancers^36,37^. HS1, HS2, and HS4 showed positive activity across multiple reporter assays, whereas HS3 exhibited relatively weaker activity (Fig. 1f). In contrast, HS3 showed strong activity in CRISPRi screens of globin gene expression, suggesting that chromatin context may be especially important for HS3 function. None of the elements had significant effects in CRISPRi growth screens, which is consistent with the globin genes not being essential for cell proliferation (Fig. 1f).

### Functional characterization assays capture shared regulatory signals but favour distinct elements

We summarized regulatory activity across open chromatin regions and compared activity scores between assays (Fig. 2a; Supplementary Table 3). Overall, activity was only weakly correlated between reporter assays and CRISPRi screens (Spearman *ρ* = -0.02∼0.09). However, concordance between the two assay classes improved when the analysis was restricted to the top 10% of regions ranked by absolute CRISPRi effect size (Extended Data Fig. 3a). Reporter assay activity was also most enriched in the strongest CRISPRi hits as measured with logistic regression (Extended Data Fig. 3a). At the most stringent threshold, each one-unit increase in reporter activity z-score was associated with a 1.8-fold increase in the odds of a CRISPRi hit (Extended Data Fig. 3b,c). Higher reporter assay activity was consistently associated with increased odds of identifying strong CRISPRi signals across individual and combined CRISPRi datasets (Extended Data Fig. 3d). Using reporter activity, we distinguished the top 1% of CRISPRi signals from other regions with AUROCs of 0.63-0.85 (Extended Data Fig. 3e). Although chromatin accessibility alone explained some of this enrichment, reporter activity remained significantly associated with CRISPRi hit status across most assays after controlling for accessibility (Extended Data Fig. 3f). Specifically, adding reporter assay activity scores improved model performance beyond considering chromatin accessibility alone, albeit modestly (relative R^2^ gain approximately 1-2%; Extended Data Fig. 3g). Together, these results indicate that CRISPRi detected regulatory activity at primarily different elements than reporter assays; however, the two assay classes converge at a subset of high activity elements (Fig 2g-h).

**Figure 2.**
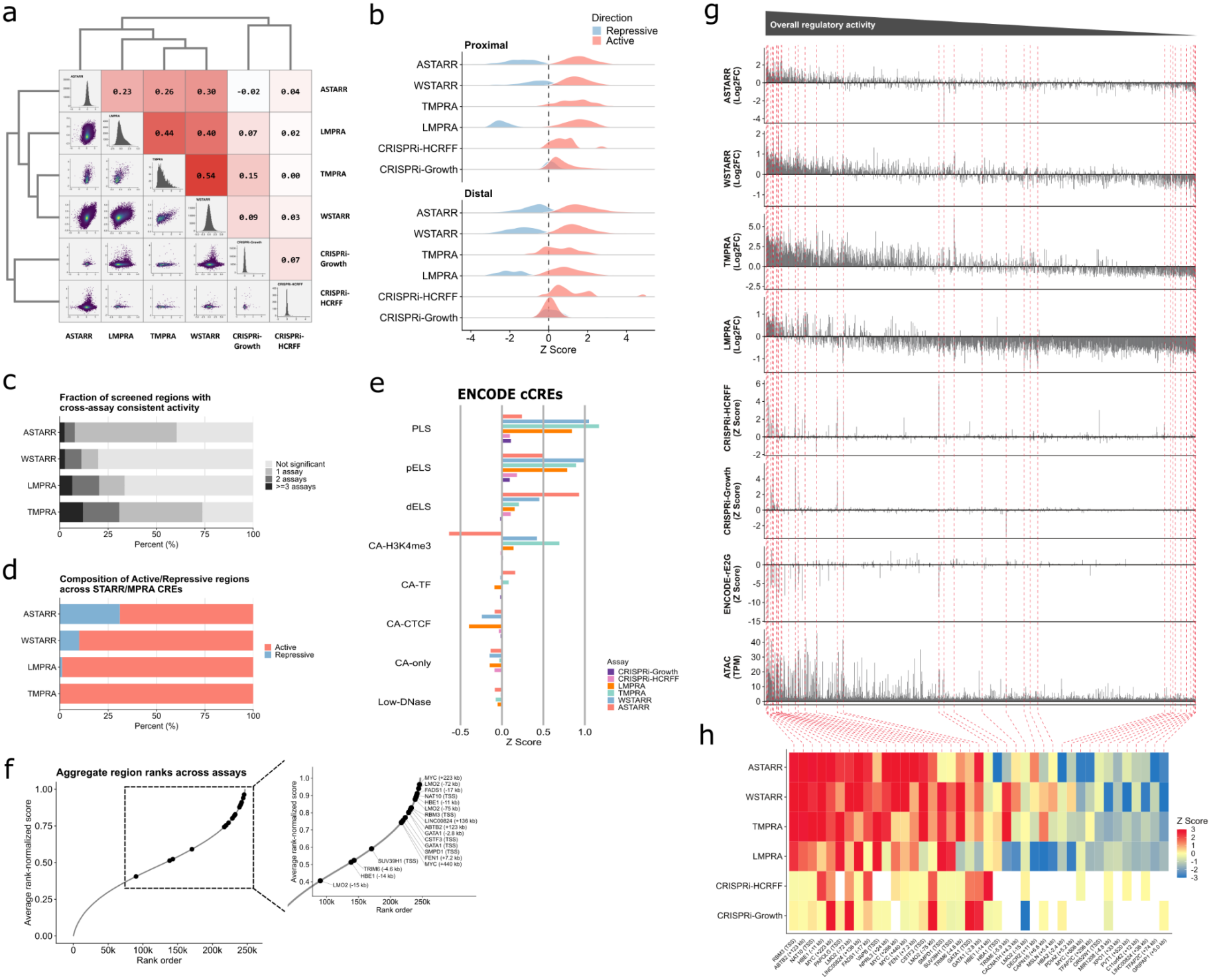
Genome-wide comparison of functional regulatory activity across STARR-seq, MPRA, and CRISPRi assays. We compared regulatory activity measured by high-throughput reporter assays and CRISPRi screens across K562 open chromatin regions. **a)** Pairwise comparison of regulatory effect sizes across functional assays. Each point represents an open chromatin region measured in both assays being compared. Spearman’s correlation was calculated across shared screened regions. **b)** Distribution of regulatory effect sizes at reporter-defined activating and repressive elements, stratified by promoter proximity. Density curve heights were scaled by the log-transformed number of regions in each activity direction, normalized within each assay and TSS proximity group. **c)** Fraction of screened open chromatin regions with cross-assay consistent significant activity in each reporter assay. **d)** Proportion of activating and repressive elements among cross-assay consistent regulatory elements detected by each reporter assay. **e)** Bar plot of bootstrapped mean standardized regulatory effect sizes across ENCODE4 cCRE categories at open chromatin regions. Error bars indicate 95% bootstrap intervals estimated from 1,000 iterations, each sampling 1,000 regions with replacement. **f)** Aggregate regulatory activity scores calculated as the mean of rank-normalized effects across the available measurements from four reporter assays and two CRISPRi assays for all open chromatin regions. **g)** Multi-track comparison of regulatory effect sizes across 1,237 open chromatin regions screened by all four reporter assays, ordered by mean rank-normalized reporter activity. Regions not screened by CRISPRi were assigned zero in the CRISPRi tracks. **h)** Z-score heatmaps of representative high- and low-scoring regions, illustrating shared strong regulatory activity and assay-specific differences across STARR-seq, MPRA, and CRISPRi assays.

### Reporter assays and CRISPRi identify enhancers, while reporter assays also detect repressive elements

We next investigated whether regulatory activity estimates from reporter assays and CRISPRi screens differed by the direction of effect and the proximity of the element to a transcription start site. To do so, we focused on regulatory elements with consistent activity across at least two reporter assays, and categorized them by these two criteria (Fig. 2b-d; Extended Data Fig. 2; Supplementary Table 4-7)

Significant CRISPRi-HCR FlowFISH effects were enriched among activating elements in reporter assays (Supplementary Table 8), with higher enrichment for promoter-proximal than promoter-distal elements (OR = 4.6 vs 2.3; 95% CI = 2.2 - 9.1 vs 1.1-4.4, *P*_adj_ = 1.7 x 10^-4^ vs. 0.02). In comparison, significant CRISPRi-Growth effects were only significantly enriched among promoter-proximal activating elements (OR = 4.3, 95% CI = 4.0 - 4.6, *P*_adj_ < 10^-15^). For CRISPRi-growth screens, enrichment was especially prominent near essential genes (Extended Data Fig. 2j). Specifically, of promoter-proximal activating regulatory elements tested in CRISPRi-Growth, those near essential genes had significant effects on proliferation more frequently than those near non-essential genes (56% versus 11%; OR = 9.9, 95% CI = 8.5-11.6, *P* < 10^-15^). Perturbing active elements near essential genes also resulted in larger effects on cell proliferation than perturbing elements near non-essential genes (median difference = 0.41, *P* < 0.0001; Cliff’s delta = 0.39).

Repressive elements were primarily detected in high-throughput reporter assays. We provide several complementary lines of evidence supporting their detection. Across regions with consistent repressive activity, promoter-proximal regions were more frequently associated with lowly expressed nearest genes in K562 cells (TPM < 1) when compared to activating elements (67% versus 18%; OR = 9.44, *P*_adj_ < 10^-50^) or regions without regulatory activity (67% versus 55%; OR = 1.62, *P*_adj_ = 2.2 x 10^-5^). Promoter-proximal repressive elements were also enriched for the repressive histone modification H3K27me3 relative to activating elements (22.4% versus 1.8%; OR = 15.9, *P*_adj_ < 10^-50^) or to regions without regulatory activity (22.3% versus 13.4%; OR = 1.9, *P*_adj_ = 3.0 x 10^-6^) (Supplementary Table 9). Overall, we detected fewer repressive than activating elements across the majority of reporter assays likely due to the minimal promoters used in their designs (Fig. 2d; Extended Data Fig. 2d).

### Transcription factor motifs distinguish active from inactive regulatory elements in functional characterization assays

To identify sequence features associated with regulatory activity across each assay modality, we trained gapped k-mer support vector machine (gkmSVM)^38,39^ models to classify active versus inactive genomic regions. These sequence models accurately predicted regulatory activity (Fig. 3a) and learned transcription factor motifs associated with active regulation (Fig. 3b). Sequence features near promoters strongly discriminated active from inactive regions across almost all assays, achieving a cross-validation area under a receiver operating characteristic curve (AUROC) around 0.9 or above (Fig. 3a). Tiling-MPRA was a notable exception, suggesting that this approach was sensitive to many sequences that were not well-explained by transcription factor binding. Promoter-distal elements showed a similar pattern overall, except in CRISPRi cell growth screens, which preferentially capture promoter-proximal effects near essential genes.

**Figure 3.**
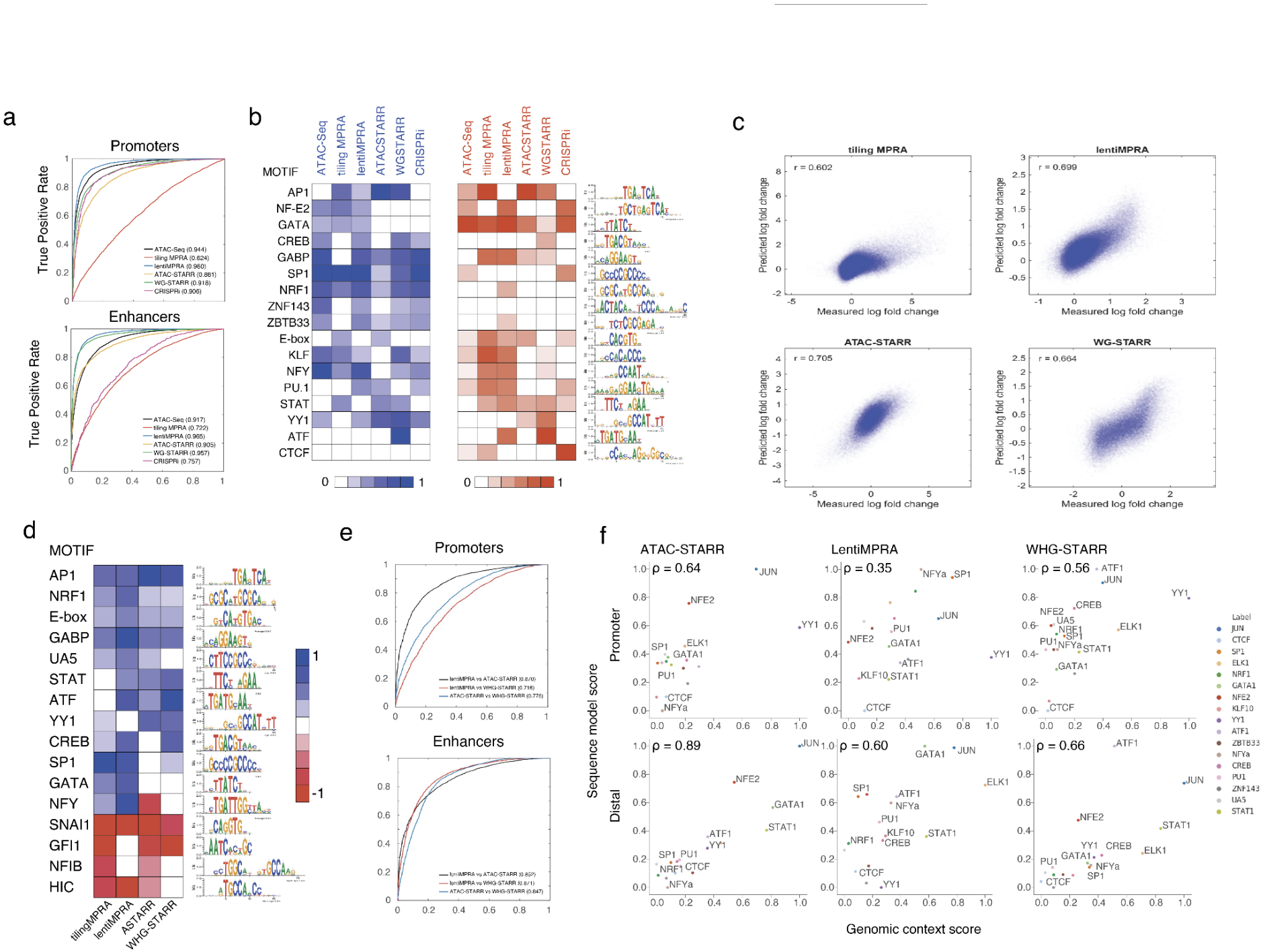
Sequence-based modeling of CREs across functional characterization assays reveals assay-specific differences in predictive features. **a)** AUROCs for the promoter and enhancer gkmSVM classification models trained on high-signal regions against GC- and repeat-matched genomic backgrounds. CRISPRi was only trained on growth phenotype data due to limited number of elements in **b)** Predictive transcription factor binding site (TFBS) motifs for genomic regions with high signal in each functional characterization assay extracted with gkmPWMlasso. Resulting Z-scores were normalized within each assay. Promoter regions in blue, distal regions in red. **c)** Scatter plot showing predicted vs measured effect for gkmSVR models. **d)** Predictive TFBS motifs from the gkmSVR models, blue = predicts high activity, red = predicts low activity **e)** AUROCs for gkmSVM classifiers trained to distinguish high-signal regions from one assay to another, split by promoter and enhancer regions. **f)** Predictive power of each motif correlates with average ChIP-seq signal of the associated transcription factor in K562 cells.

Although there were some differences in the sequence features associated with the largest signals of each assay (Fig. 3c), the predictive transcription factors motifs were mostly similar (Fig. 3b). Those motifs include both broadly utilized and cell-type specific transcription factors, including the strongly enriched activator protein 1 (AP-1) and SP1 motifs. We identified activating motifs related specifically to the megakaryocyte and erythroid lineage of K562 cells including the GATA-binding factor family^40^, erythroblast transformation specific (ETS) factors GABP and PU.1^41^, zinc finger and BTB domain (ZBTB) proteins such ZNF143^42^ and NFE2^43,44^.Together, these findings demonstrate that high-throughput reporter assays capture regulatory activity from a wide range of transcription factors.

As a complementary approach, we modeled the full range of regulatory activity, including negative signals, with gkm-SVR to identify sequence features that quantitatively predict the activity observed in high-throughput reporter assays. The models fit well across the range of regulatory activity, including negative effects (Fig. 3c). Overall, gapped k-mer sequence features explained 36 - 50% of the variation in reporter assay signal (Fig. 3c). With this regression approach, we again identified substantial similarity in the transcription factor motifs that predict regulatory signals across assay modalities (Fig. 3d). In addition, we identified transcription factor motifs for four repressors associated with a decrease in regulatory element activity: SNAI1^45^, GFI1^46^, NFIB^47^, and HIC^48^. These observations indicate that high-throughput reporter assays are capable of measuring bona-fide repressor elements.

Our analysis also identified preferences in the transcription factor activity identified in different assays (Fig. 3e). We trained gkm-SVM classifiers to discriminate the most active elements of one assay from those of another, achieving high AUROC for distal elements (0.85-0.87), and moderate to high for promoter elements (0.72-0.87) (Fig. 3e). Sequence features were most similar between assays at promoter regions, with the exception of lentiMPRA vs ATAC-STARR. This difference was driven largely by common promoter motifs, NFY, which is predictive of high signal for lentiMPRA, but low signal for ATAC-STARR (Fig. 3b,d; Extended Data Fig. 4a). At distal regions, there were several additional transcription factor motif preferences for each assay (e.g., SP1, GATA, NFY for lentiMPRA; AP1 and YY1 for ATAC-STARR; ATF for WHG-STARR; Extended Data Fig. 4a).

We next asked if these assay specific differences prevent sequence models from transferring between assays. Both the gkmSVM classifiers (0.53-0.73) and the gkmSVR models (0.61-0.79) retained most of their performance on assays they were not trained on (Extended Data Fig. 4b). However, the ATAC-STARR-seq gkmSVR model only performed well on its own element set (0.68 versus 0.38-0.51), suggesting this model has learned something specific to this assay. Comparing the highest- and lowest-activity signal for each assay, we determined that GC content alone separated low-activity ATAC-STARR elements (AUROC 0.88-0.90), but poorly predicted element activity in other assays (AUROC 0.60-0.66; Extended Data Fig. 5a,b). Test sequences with high GC content (>70%) in ATAC-STARR were associated with largely negative effect sizes and correlated strongly with regulatory signals (Extended Data Fig. 5a,c-f). For the sequences with GC content <70%, motifs predictive of ATAC-STARR signal varied with GC content. Specifically, motifs associated with distal enhancer activity (AP-1, STAT, ATF) were predictive at lower GC content, whereas largely promoter associated motifs (GABP, CREB, YY1) were predictive at higher GC content (Extended Data Fig. 5g). Finally, the negative predictive power of GFI and REST was GC-dependent (Extended Data Fig. 5g).

To test whether the sequence features learned by these models correspond with measured transcription factor occupancy, we correlated each gkmSVM sequence weight with the ChIP-seq signal of its matched transcription factor across the 17 motifs identified(Fig. 3f; Extended Data Fig. 6a-c). Weights and occupancy agreed across both promoter and distal elements (median *ρ* = 0.60), indicating that the models learned genuine sequence features associated with reporter assay activity. Agreement was highest in distal ATAC-STARR elements (*ρ* = 0.89), and lowest for promoter-proximal LentiMPRA elements (*ρ* = 0.35).

### Functional assays capture diverse regulatory mechanisms

To test whether the different functional element classes identified by reporter assays recruit distinct regulatory machinery, we assessed the occupancy of all 522 ENCODE ChIP-seq^3^ chromatin features in K562 cells at these sites (Fig. 4a; Extended Data Fig. 7a). Promoter-proximal activating regulatory elements were enriched for RNA PolII and the elongation factor SUPT5H, active promoter histone marks (H3K9ac, H3K4me3, and H3K27ac), along with histone-modifying enzymes (EP400 and PHF8) and promoter-associated transcription factors such as YY1. By contrast, AP-1 and ATF binding characterized promoter-distal elements. Repressive elements in reporter assays instead recruited REST, REST-associated co-repressors, HDAC1/2, and PRMT5. Conversely, active elements detected by reporter assays were depleted for chromatin organization factors such as CTCF, SMC3, STAG1, and RAD21, signifying their independence of chromatin context (Extended Data Fig. 7b). Together, these factor profiles show that reporter assays reveal distinct classes of regulatory elements distinguishable by activity direction and chromatin context.

**Figure 4.**
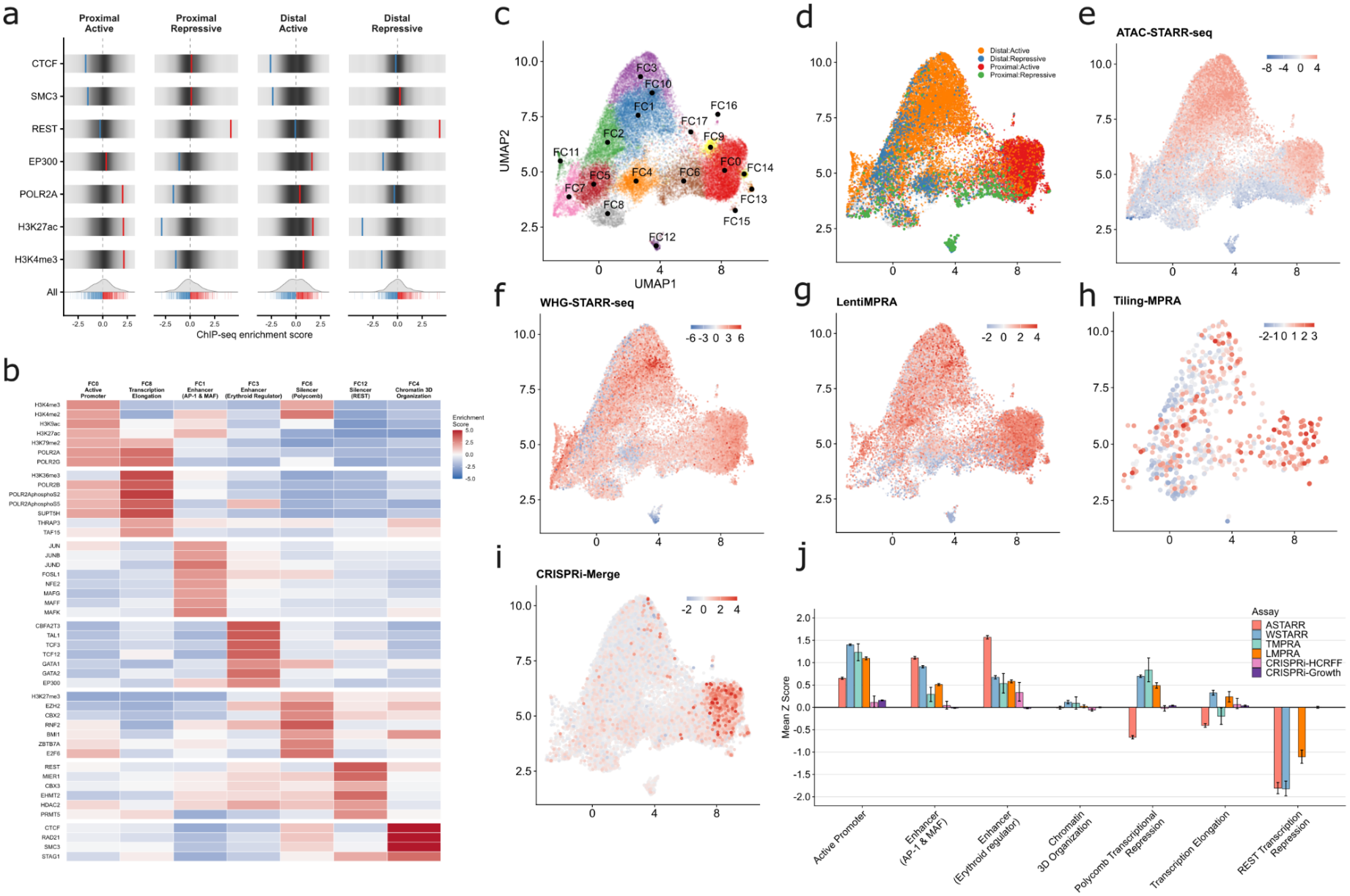
ChIP-seq occupancy at CREs and chromatin-context clustering decompose CREs into regulatory subtypes with distinct assay readouts. **a)** Distribution of ChIP-seq enrichment scores for all factors at open chromatin regions (n = 131,701) partitioned by STARR/MPRA-defined regulatory categories, and compared with inactive open chromatin regions matched by chromatin accessibility and GC content. Vertical bars signify enrichment of selected ChIP-seq targets (red = positive; blue = negative) against background distribution (gray stripes). **b)** Heatmap of ChIP-seq enrichment across functional clusters (FCs) annotated by enriched ChIP-seq targets. **c)** UMAP projection of consensus regulatory regions (n = 33,953) colored by FCs identified using chromatin context. Consensus CREs were defined by open chromatin regions containing significant regulatory effect in at least two STARR-seq, MPRA or CRISPRi assays. **d)** UMAP projection of consensus regulatory regions labeled by STARR/MPRA-defined regulatory direction and promoter proximity. **e-i)** UMAP projection of consensus regulatory regions colored by regulatory effect sizes across functional assays. CRISPRi Z-scores were averaged across CRISPRi-HCR FlowFISH and CRISPRi-Growth when both assays were available. **j)** Mean regulatory activity across assays for each functional cluster. Error bars represent 95% bootstrap confidence intervals (1,000 iterations).

Multiple transcription factors often bind the same genomic regions forming distinct modules ^49–51^. To evaluate if different functional assays are preferentially sensitive to such modules, we clustered a consensus set of 33,953 regulatory elements defined as open chromatin regions with significant regulatory activity in at least two assays (Extended Data Fig. 2; Supplementary Table 10) based on the same ChIP-seq assays as above. We identified 18 regulatory element clusters, referred to as functional clusters (FCs) (Fig. 4b,c; Extended Data Fig. 7a,c; Supplementary Table 11-13), with several corresponding to activating and repressive regulatory activity (Fig. 4d; Supplementary Table 14). For example, we identified distinct modules of enhancer activity such as a cluster of AP-1 and MAF-bound elements (FC1) and a cluster bound by hematopoietic transcription factors including GATA factors and TAL1 (FC3) (Fig. 4b; Extended Data Fig. 7c,d). That annotation also identified distinct clusters of repressive elements (e.g. polycomb-associated FC6 and REST-associated FC12), and elements associated with chromatin interactions (e.g. FC4). Enrichment patterns of cCREs ^1^ and ChromHMM chromatin-state annotations further support the regulatory annotations assigned to these clusters (Extended Data Fig. 7d,8).

We then tested if different reporter assays or CRISPRi screens detect activity in those clusters (Fig. 4e-j). Functional characterization assays were most consistent detecting activity of elements in the active promoter cluster (FC0). Distal enhancer clusters (FC1 and FC3) and the REST-associated repressive cluster (FC12) also had concordant activity across reporter assays. Reporter assays gave conflicting results for elements in the Polycomb-associated cluster (FC6) and the transcription elongation cluster (FC8). In those clusters, ATAC-STARR reports a greater abundance of repressive elements than the other reporter assays. That may be due to preferences in the sequences where TN5 transposition occurs in the ATAC-seq protocol, or due to the shorter overall fragment size in ATAC-STARR-seq compared to whole genome STARR-seq.

Interestingly, the chromatin organization cluster (FC4) contained both activating and repressive reporter signals within individual reporter assays. The cluster also had a mixed chromatin-state profile, with enrichment for both active and repressive ChromHMM states (Extended Data Fig. 8). We conclude that FC4 includes regulatory elements with different architectural and transcriptional roles, indicating that a subset of CTCF binding sites also include gene regulatory signals promoters, consistent with previous studies ^52^.

### Genomic Context Distinguishes Enhancer Activity Across Assays

Having categorized which elements a functional assay calls active, we sought to distinguish the contribution of both sequence and chromatin context on element activity for each assay. For each tested element within each functional assay applied to K562 cells, we deconstructed five families of features and fit a penalized logistic regression for each assay (Extended Data Fig. 10a). We scored against GC content, chromatin context (DHS class and promoter proximity), sequence content (gkmSVM scores), TF occupancy (NMF analysis on K562 cell ChIP-seq) and histone modification enrichment. This model revealed a dissociation between assay archetypes (Extended Data Fig. 10b). In MPRA formats, sequence content is the driving determinant, explaining 11.2-21.6% of the model’s deviance over GC and chromatin context and TF occupancy adding only 0.3-3.5%. CRISPR assays were opposite, with sequence content contributing nothing, but TF occupancy and chromatin context explaining 2-35% of activity. The STARR-seq approaches fell between the two, with sequence content, TF occupancy and chromatin context contributing similarly. In other words, whether an element drives activity from a reporter assay is largely a property of sequence, whereas whether it is required at its native locus is a property of element accessibility and occupancy. Together, this model characterized a sequence and native context dependence of active elements in high-throughput functional assays, distinguishing sequence potential from endogenous requirement.

### Enhancers lacking local cohesin signatures interact with distal promoters

A significant portion of distal enhancers lack canonical markers of chromatin extrusion, the prevailing model that explains long-range DNA interactions. For example, the FADS locus contains distal consensus enhancers that lack ChIP-seq signal for the canonical cohesin-extrusion markers CTCF, RAD21, and SMC3 (Fig. 5a). To systematize that observation, we classified consensus enhancers as positive or negative for those canonical cohesin-extrusion factors (CCE+ vs CCE-) (Fig. 5b). We next investigated if CCE- elements physically interact with distal active promoters using ENCODE *in situ* Hi-C data^53^. As expected, metaloop plots of CCE+ promoter-enhancer pairs and accessible controls both exhibited strong enrichment for contacts, presumably driven by local cohesin activity. Strikingly, CCE- promoter-enhancer pairings showed a more distinct enrichment in contact frequency over accessible controls centered at the enhancer, suggesting that enhancers can interact with distal promoters in the absence of local cohesin binding (Fig. 5c). Further supporting that CCE- enhancers interact with distal promoters, we identified enrichments for chromatin associated features including RNA polymerase II subunits, transcription-associated proteins (e.g., TAF9B and SUPT5H), chromatin regulators (e.g., MBD2 and ASH1L), promoter-associated histone modifications (e.g., H3K4me3), as well as transcription factors associated with stabilizing 3D looping (e.g., NFYA) (Extended Data Fig. 9). These findings support recent models of noncanonical looping interactions, or microcompartments, where functional enhancers can make productive contacts independent of local cohesin binding. Additionally, some of those interactions may occur within cohesin loops that constrain interactions with target promoters ^54,55^.

**Figure 5.**
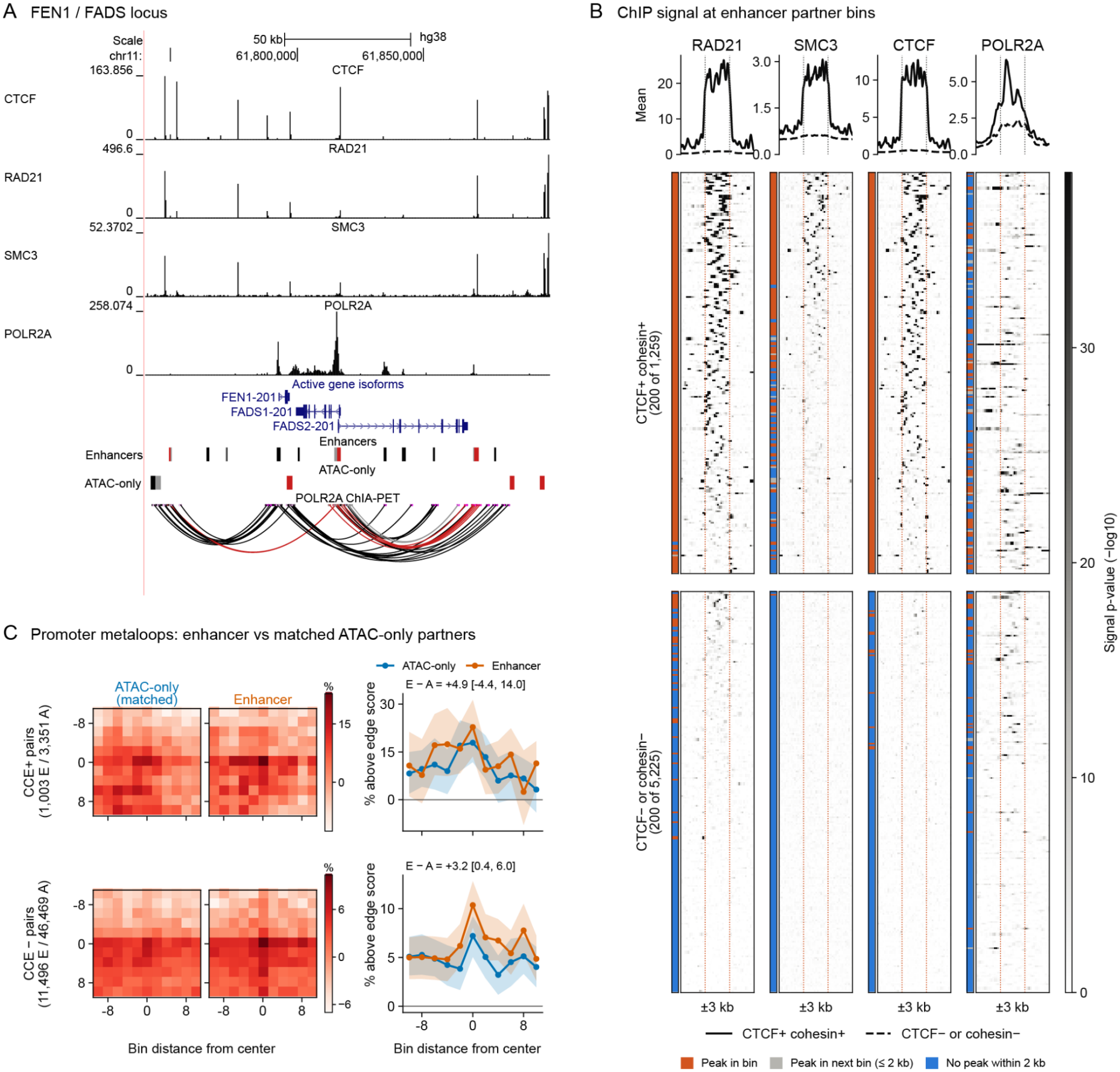
Enhancers-Promoters Loops Form in the Absence Of Local CCE. (A) UCSC Genome Browser screenshot of FENS/FADS gene locus with consensus enhancers, K562 CTCF, RAD21, SMC3, and POLR2A signal p-values, and K562 POLR2A ChIA-PET loops, with enhancers colored by CCE status (red: +, black: -). Genes other than FEN1 and FADS 1-2 and not linking enhancers to actively transcribed FEN1 or FADS 1-2 promoters not shown. (B) Visualization of ChIP signal p-value signal in a +/- 3kb region surrounding a sample of 200 random CCE+ and CCE- enhancer partner bins using mean signal at 20bp resolution for CTCF, SMC3, RAD21, and PolII. Heatmaps show distribution for each enhancer (top: CCE+, bottom: CCE-). Each row corresponds to a single enhancer; and each enhancer is color coded according to overlap (red), adjacency (grey), or distal (blue) status for CTCF/SMC3/RAD21 peaks. The CCE+ enhancers, which are SMC3 and RAD21 peak-overlapping by definition, also show strong enrichment of ChIP-seq signal for the peaks they overlap, whereas the CCE- enhancers at the bottom show low to no signal of corresponding ChIP-seq signal p-values. Curves at the top of the heatmaps show column means (solid: CCE+, dashed: CCE-), again demonstrating a substantial difference of ChIP-seq signal. (C) Metaloop plots from in-situ K562 Hi-C data centered at putative promoter-enhancer pairs (middle) for CCE+ and CCE- enhancers-promoter pairings, and metaloop plots of matching control ATAC-seq peaks-promoters (left), with curves depicting the % signal above the edges plotted through the central dot of enhancer vs. ATAC control dot scores; with shaded regions showing bootstrap confidence intervals for the entire window surrounding the enhancer (right). Notably, both CCE+ and CCE- enhancer-promoter pairs are higher than the corresponding ATAC controls at the interaction locus (center), with CCE- enhancer pairings showing a more pronounced central enrichment and greater separation between the confidence intervals at the center compared to controls, revealing that enhancer signature in CCE- pairings contribute to more pronounced long range interactions between promoter-enhancers. E-A difference value and 95% confidence intervals of E-A values separating from controls are shown at the top of curves.

## Discussion

As part of the final Encyclopedia of DNA Elements (ENCODE), we report the first genome-wide functional characterization efforts completed as part of that project. The resulting compendium relates measures of regulatory activity from over 300 experiments to underlying DNA sequences, transcription factor binding, and chromatin state. We show that while the noncoding genome contains millions of accessible and candidate regulatory elements, only a fraction encode measurable regulatory activity or function. Those functional elements represent several different subclasses of enhancers and repressors, and nearly all are found in accessible chromatin.

This manuscript substantially expands on previous comparative analyses of reporter assays. In particular, Inoue et. al., and Klein et. al., systematically compared high-throughput reporter assay designs, including episomal versus integrated constructs^21,56^. While those studies demonstrate a higher degree of agreement among assays, they were limited to a common set of ∼2,500 synthetic DNA fragments focused on predicted enhancers, and do not reflect the diversity of plasmid backbones, DNA fragment libraries, and other experimental methods used in different labs. We show that extending to more diverse reporter assays reveals substantially less agreement among assays beyond the strongest enhancers. Much of that variation is explained by sensitivity to different subclasses of regulatory elements. Additional variation is likely due to low power to detect repressive elements. These results strongly inform the design of future reporter assays. For example, studies of distal regulatory elements will likely benefit from placing regulatory elements downstream of the promoter, whereas studies of repression will benefit from stronger promoters.

Similarly, previous comparisons of CRISPR screening technologies has shown that different approaches are better suited to test different hypotheses. For example, Yao et al found that CRISPR-based epigenome perturbations are better suited than CRISPR-based genome editing for perturbing regulatory element activity^26^. This study expands upon those previous efforts both by evaluating millions of CRISPR perturbations, and doing so alongside high-throughput reporter assays. In doing so, we reveal that CRISPRi screens are much more sensitive to chromatin states, while reporter assays are primarily sensitive to DNA sequence. We infer that reporter assays are a model of accessible chromatin and that the mechanisms that establish chromatin accessibility are only partly controlled by the immediate DNA sequence. For example, ongoing studies have demonstrated that even in large DNA constructs (∼150 kb), regulatory activity is heavily dependent on the surrounding genomic context^57^. The physical proximity of regulatory elements in the nucleus is likely a substantial contributing factor^58^.

Together, this study shows that functional assays distinguish several different mechanisms that contribute to regulatory element activity in the genome. In that framework, reporter assays establish the regulatory potential of DNA sequences, and thus serve as a model of accessible chromatin. That includes detecting activity at latent regulatory elements that are accessible in a wide range of other cell types. Meanwhile, CRISPR screens on gene expression are more sensitive to chromatin states and long-range enhancer:promoter interactions which are determined only partly by the immediately underlying DNA sequence. The differences between reporter assays and CRISPR screens leaves open questions about the factors that determine chromatin accessibility and promoter interactions beyond immediate transcription factor binding sequences. Extending CRISPR screens across highly diverse cell contexts will likely be a critical next step towards addressing those questions. Finally, CRISPR screens on cell phenotypes involve many additional downstream mechanisms such as gene regulatory networks, and thus reflect the complex ways combinations of genes contribute to cellular phenotypes.

## Extended Data Figures

**Extended Data Figure 1.**
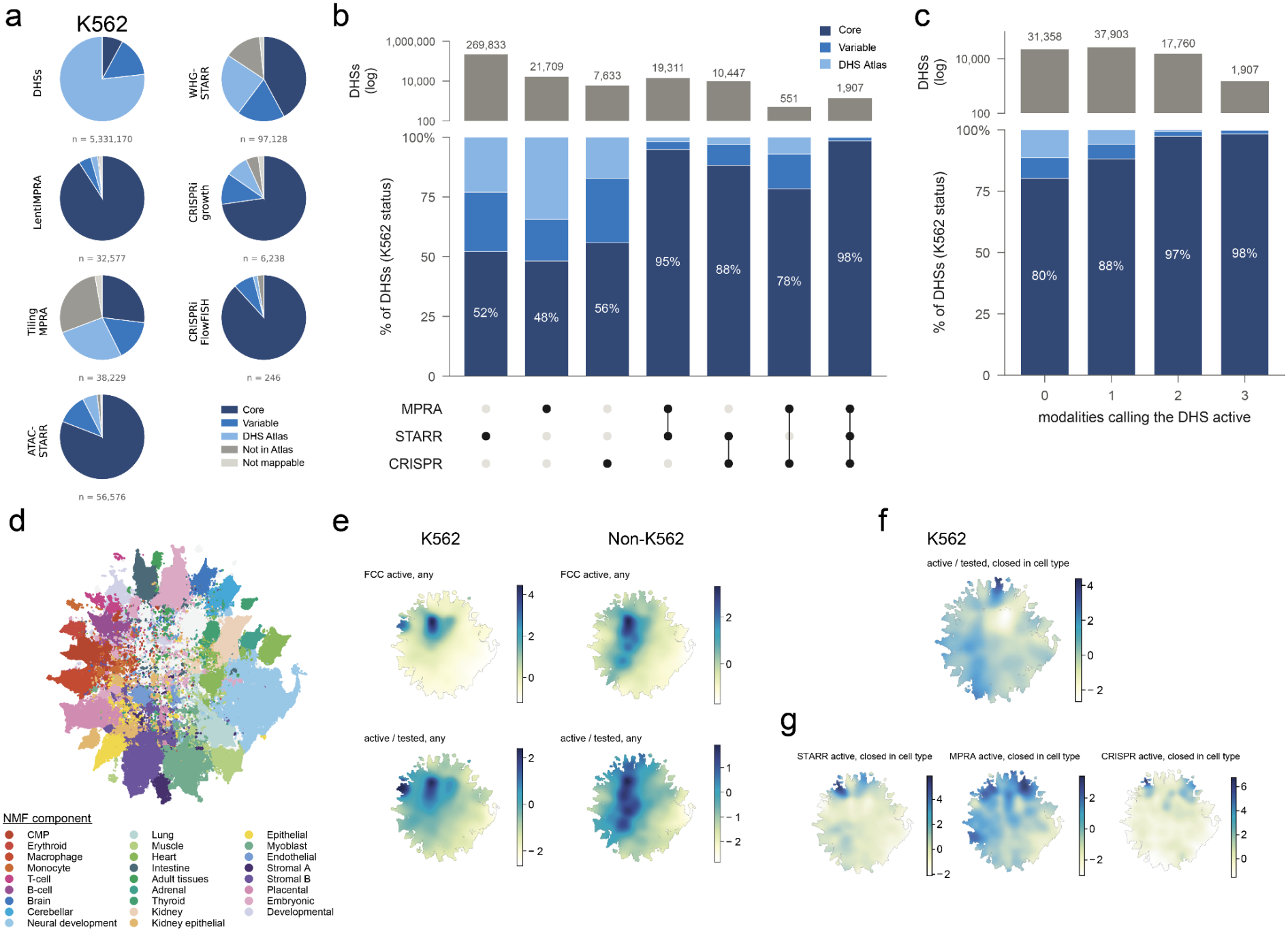
Integration of K562 Functional Characterization data with ENCODE DHS Atlas. **a)** Pie charts showing the distribution of DHS class in K562 for the full ENCODE DHS Atlas, and for the active DHS reported by each functional assay subtype performed in K562 cells. **b)** Upset plot depicting intersections of active DHSs aggregated across each major functional assay modality in K562 and the proportion of each DHS class (MPRA = LentiMPRA + Tiling MPRA; STARR = ATAC-STARR + WHG-STARR + eSTARR; CRISPR = CRISPRi (Flow-FISH, HCR-FlowFISH, Perturb-seq, growth) + CRISPR deletion). **c)** Proportion of DHS class for DHSs tested by all three modalities (n=88,928) split by the number of functional assay modalities that call them active in K562 cells. **d)** t-SNE visualization of NMF accessibility programs for the ENCODE DHS Atlas (Boytsov, Abramov, ENCODE companion, in submission). Points are coloured by each DHS’s major NMF component **e)** FCC activity overlay of NMF t-SNE to depict the distribution of active DHSs for all assays performed in K562, and non-K562 cell types. Colour is the z-scored proportion of DHS with activity. **f)** Activity in any FCC assay of DHSs closed in K562 cells mapped to the ENCODE DHS Atlas t-SNE. A DHS is closed if it is in the DHS Atlas but not called in any K562 DNase-seq sample. Colour represents z-scored proportion of active DHS / tested DHS. **g)** Assay-specific activity of DHSs closed in K562 for STARR-seq, MPRA and CRISPR experiments.

**Extended Data Figure 2.**
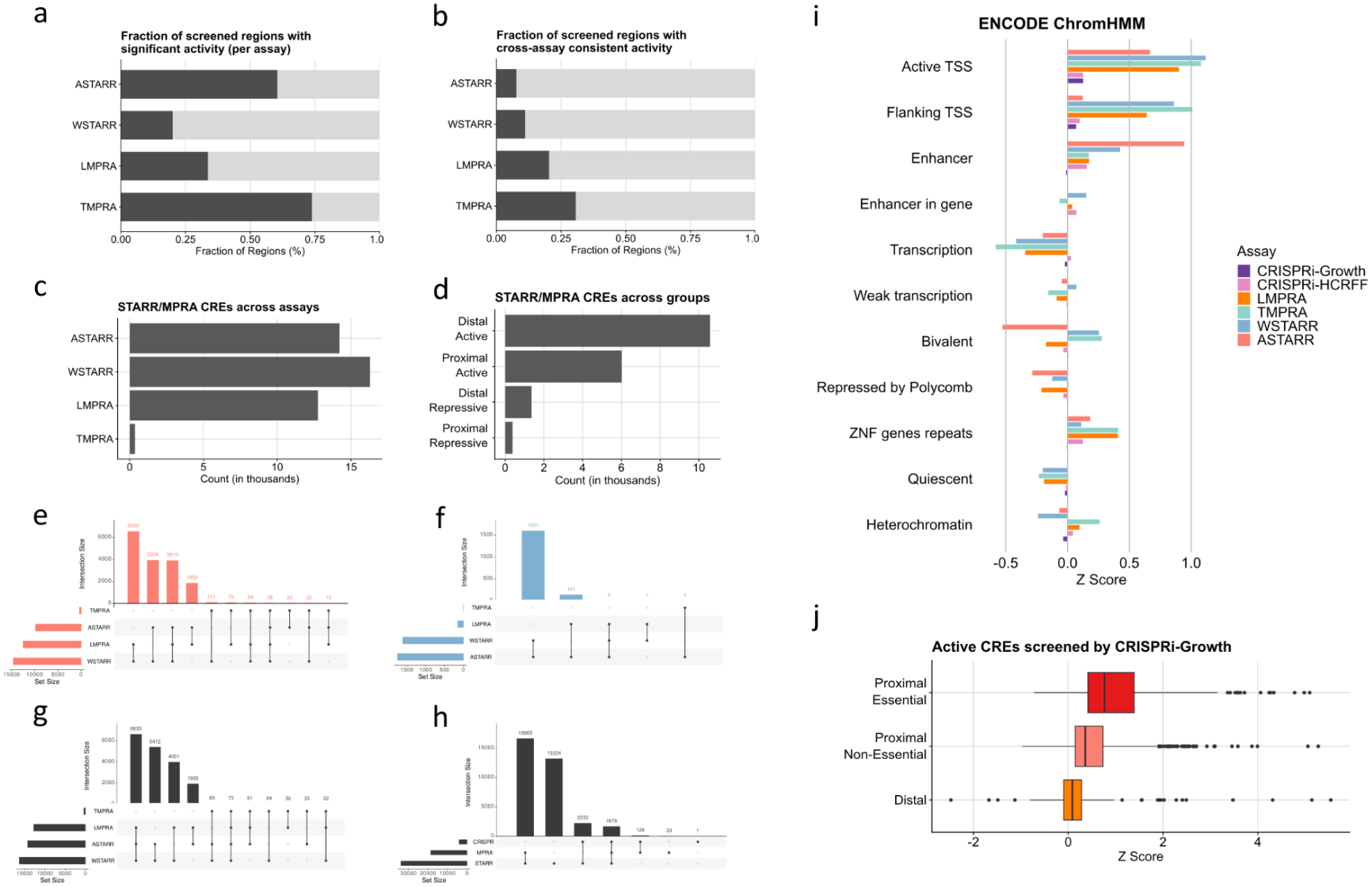
Assay-specific and cross-assay-consistent CRE calls across STARR-seq and MPRA assays. **a)** Fractions of screened open chromatin regions containing significant regulatory activity in each reporter assay, using peak calls from Zhang et al. 2025. Significant fractions ranged from approximately 20% in whole-genome STARR-seq to 74% in tiling MPRA.**b)** Fraction of screened open chromatin regions retained after cross-assay voting. Each significant region was retained if it was also significant in at least one other reporter assay with the same activity direction. The retained fractions were lower than the individual-assay fractions in (**a**) across all reporter assays, with approximately 8% for ATAC-STARR-seq, 11% for whole-genome STARR-seq, 20% for LentiMPRA and 31% for tiling MPRA. **c)** Number of cross-assay-consistent STARR/MPRA CREs detected by each reporter assay. **d)** Number of cross-assay-consistent STARR/MPRA CREs stratified by regulatory direction and transcription start site proximity, including promoter-proximal activating, promoter-distal activating, promoter-proximal repressive and promoter-distal repressive CREs. **e, f)** Upset plots of open chromatin regions with concordant activating (e) or repressive (f) activity in at least two reporter assays. **g)** Upset plot that combines **e** and **f** to show the number of CREs with concordant significant activity across high-throughput reporter assays. **h)** Upset plot of consensus CREs defined across STARR-seq, MPRA, CRISPRi and ENCODE-rE2G datasets. Consensus CREs were defined as open chromatin regions with significant regulatory activity in at least two functional assays. This resulted in approximately 34k of 150k open chromatin regions that met this criterion and were retained for downstream UMAP and clustering analyses. **i)** Bar plot of mean standardized regulatory effect sizes across ENCODE4 ChromHMM chromatin states. Error bars indicate 95% confidence intervals estimated via bootstrapping with 1,000 iterations, each sampling 1,000 regions with replacement. **j)** Boxplot of CRISPRi-Growth effect sizes across CREs stratified by promoter proximity and nearby gene essentiality. Promoter-proximal CREs were stratified by nearest-gene essentiality using DepMap Achilles common essential gene annotations (v24Q2). Proximal CREs near essential genes had higher CRISPRi-Growth effect sizes than proximal CREs near non-essential genes (median difference = 0.406, Cliff’s delta = 0.388, empirical *P* < 0.0001; one-sided permutation test with 10,000 iterations). Proximal non-essential CREs also had higher effect sizes than distal CREs (median difference = 0.282, Cliff’s delta = 0.461, empirical P < 0.0001). The difference between proximal essential and proximal non-essential CREs was significantly larger than the difference between proximal non-essential and distal CREs, with a contrast difference of 0.125 (empirical *P* = 0.0272).

**Extended Data Figure 3.**
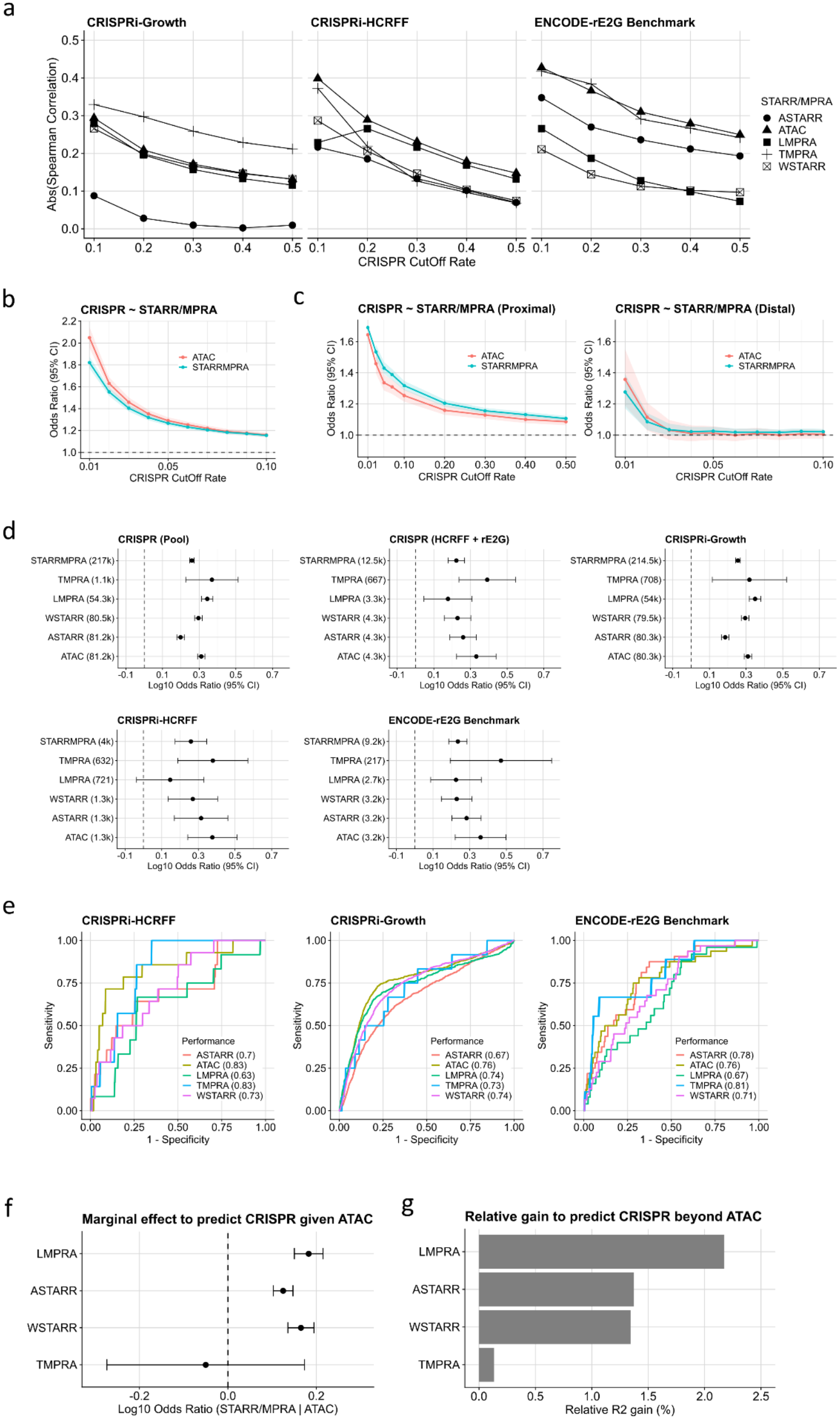
Predicting regions with strong CRISPRi signals using STARR/MPRA scores. **a)** Spearman correlations between CRISPRi and reporter assay signals after restricting the analysis to regions with stronger CRISPRi effects. For each CRISPRi-reporter assay pair, regions were ranked by absolute CRISPRi signal, and Spearman’s ρ was calculated across regions passing each CRISPRi signal cutoff. Correlations increased after restricting to regions with stronger CRISPRi effects. **b)** Odds ratios and 95% confidence intervals from logistic regression models testing whether STARR/MPRA scores or ATAC accessibility predicted regions with strong CRISPRi effects. For each CRISPRi assay, positive hits were defined using quantile-based thresholds of absolute CRISPRi scores, such as the top 1%, 5% and 10% of regions. Regions were then labeled as hits or non-hits and regressed against STARR/MPRA z-scores and ATAC TPM. Both STARR/MPRA scores and ATAC accessibility predicted top CRISPRi hits. As the CRISPRi threshold became less stringent, from the top 1% to 10%, odds ratios decreased from approximately 2.0 to 1.2. **c)** Odds ratios and 95% confidence intervals from the logistic regression analysis in (**b**), repeated separately for promoter-proximal and promoter-distal open chromatin regions. **d)** Odds ratios and 95% confidence intervals for each reporter assay-CRISPRi pair. CRISPRi-positive regions were defined as regions in the top 1% of absolute CRISPRi scores for each CRISPRi assay. Regions were labeled as hits or non-hits and regressed against the corresponding reporter assay z-scores. **e)** ROC curves evaluated the ability of reporter assay scores and ATAC accessibility to predict regions with the top 1% of CRISPRi signals. AUROC values ranged from 0.6 to 0.85. ATAC accessibility had the highest performance for CRISPRi-HCR FlowFISH (AUROC = 0.83) and CRISPRi-Growth (AUROC = 0.76). **f)** Marginal contribution of STARR/MPRA scores to CRISPRi prediction beyond ATAC. The forest plot shows odds ratios for predicting CRISPRi-defined positives after controlling for ATAC, and the bar plot shows the relative R² gain beyond the ATAC-only model. CRISPRi screens were pooled, and positives were defined as regions in the top 1% of at least one CRISPRi screen. We used nested logistic regression and likelihood ratio tests to test whether each reporter assay added predictive information beyond ATAC. After controlling for ATAC, ATAC-STARR-seq, whole-genome STARR-seq and LentiMPRA each contributed significantly to CRISPRi prediction (*P* < 10^-25^), improving relative R² by approximately 1-2%. LentiMPRA had the largest marginal gain: a one-SD increase in LentiMPRA score was associated with a 1.5-fold increase in the odds of CRISPRi-positive classification (OR = 1.52; R² gain approximately 2.2%).

**Extended Data Figure 4.**
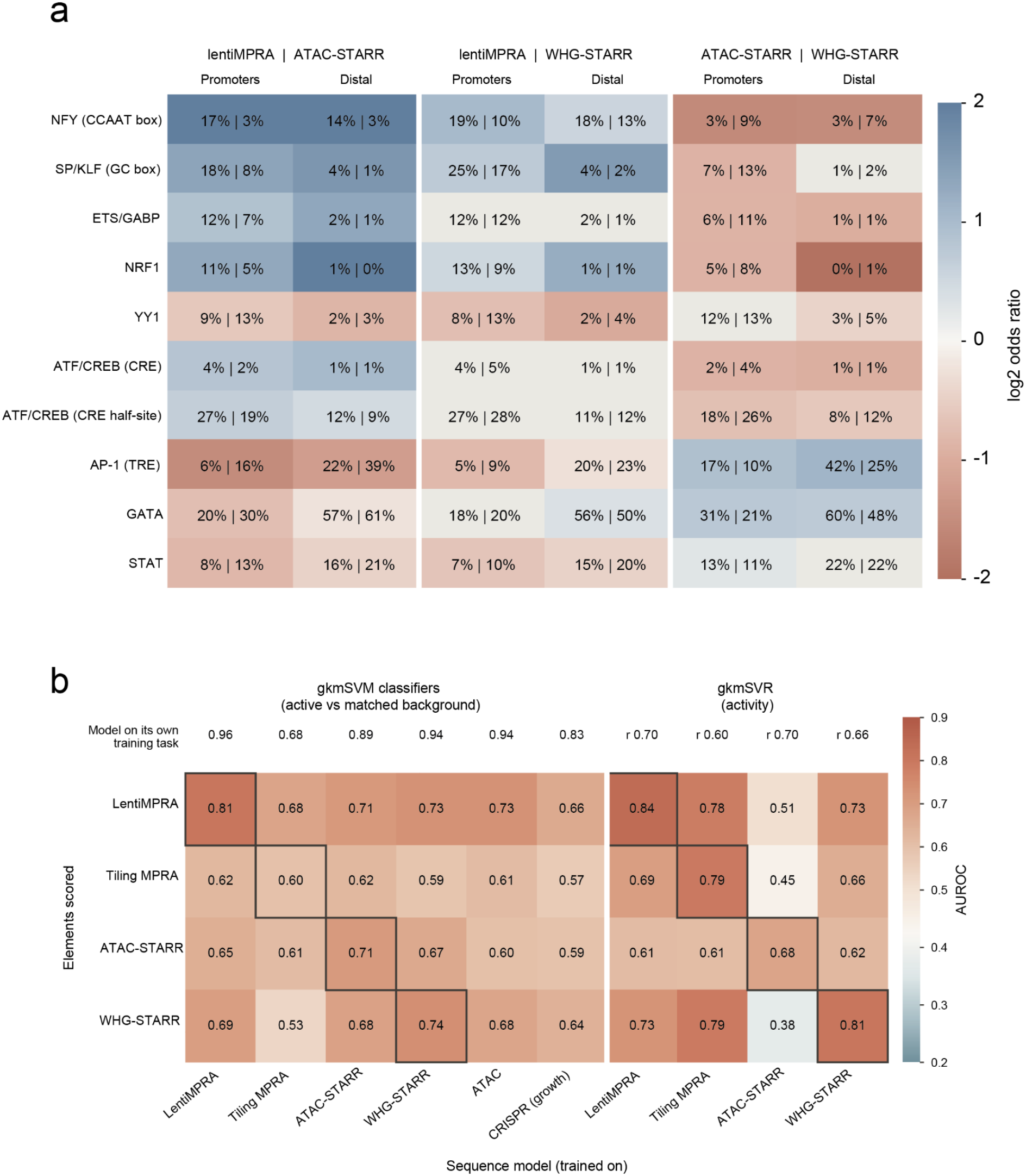
Assay-specific sequence features learned from gapped k-mer SVM and SVR. **a)** Consensus motif occurrence in the active elements used to train each pairwise gkm-SVM classifier (Fig. 3e), split by promoter and distal elements. Percentage represents the proportion of elements containing ≥ 1 motif matched in assay A / assay B. Fisher’s exact test, BH-corrected. **b)** AUROC of each gkm model (classifiers trained against matched inactive background set, gkmSVR trained on activity) for distinguishing active from inactive tested K562 elements in each assay (rows). Boxes denote the assay that model was trained on. The CRISPR gkmSVM was trained on proliferation screens only, and no gkmSVR was trained on CRISPR data.

**Extended Data Figure 5.**
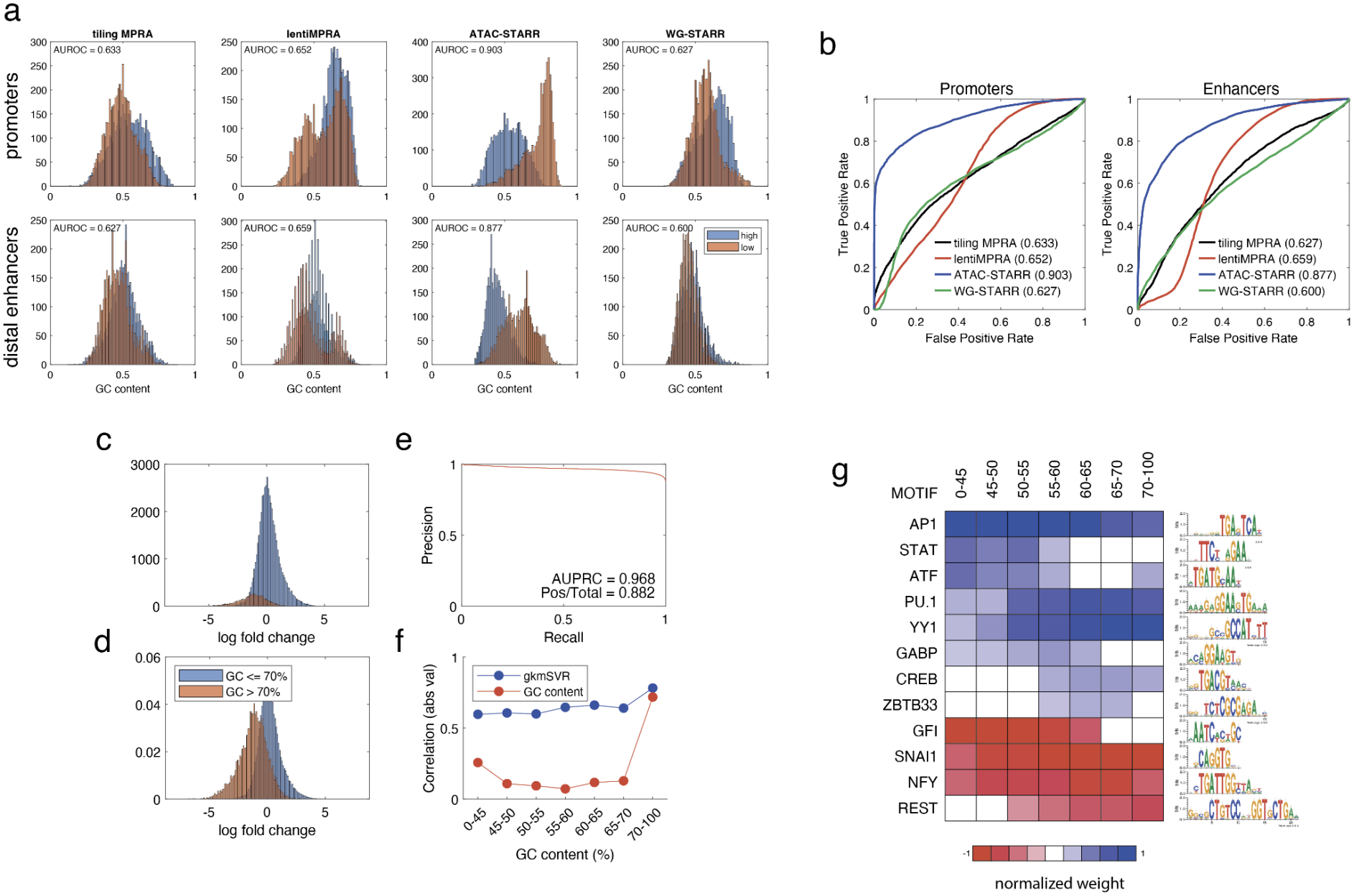
Effects of GC content on reporter assays. **a)** Distribution of GC content for each reporter assay in promoter and distal tested regions for the 5000 highest (blue) and lowest (orange) scoring region of each assay. **b)** The AUROC for each reporter assay calculated using the GC content as a predictor. **c)** Raw and **d)** normalized distribution of ATAC-STARR-seq signal for sequences with ≤ 0.7 GC content (blue) and > 0.7 GC (orange). **e)** ATAC-STARR-seq AUPRC curve for sequences ≤ 0.7 GC content vs > 0.7 GC content, where Pos/Total reflects the AUPRC of random assortment. **f)** Correlation of ATAC-STARR-seq gkmSVR models trained with sequences binned by their GC content (blue), compared the correlation when using GC content as a predictor (red). **g)** Predictive motifs from the ATAC-STARR-seq gkmSVR models binned by % GC content**. h)** AUROC for GC content as a predictor for the 5000 highest vs lowest scoring regions for each assay.

**Extended Data Figure 6.**
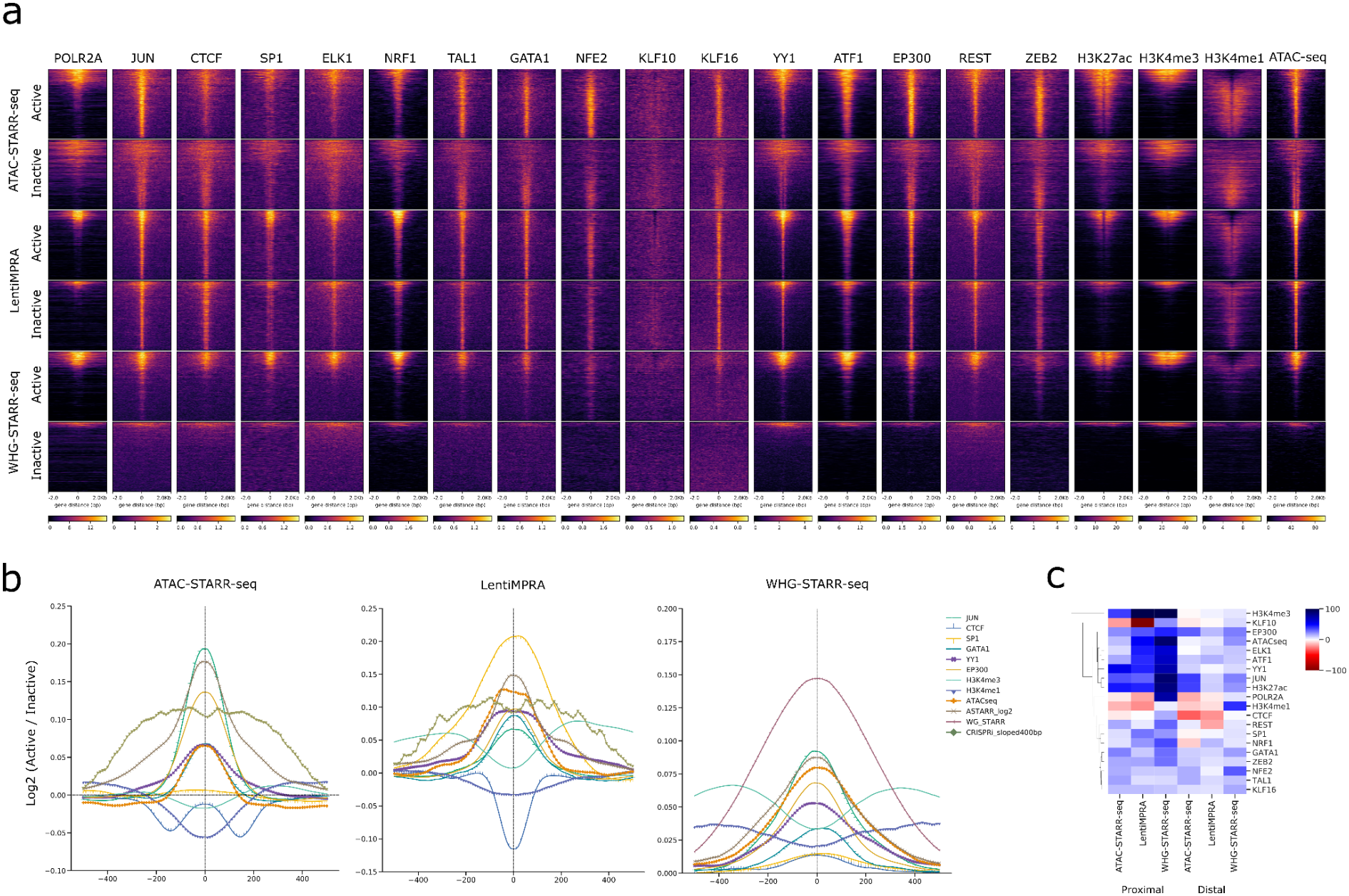
ChIP-seq profiles of selected factors at active and inactive regions across genome-wide reporter assays. **a)** Heatmaps showing ChIP-seq significance signals (-log10 *P* value) for transcription factor occupancy and chromatin context at 5,000 active and 5,000 GC-matched inactive functionally tested regions in the genome-wide assays ATAC-STARR-seq, whole-genome STARR-seq (WHG-STARR-seq), and LentiMPRA. Factors were selected to match results of gkmSVM and gkmSVR sequence models (Fig. 3). Inactive regions were restricted to those overlapping open chromatin regions. Signal was extracted from bigWig tracks within ± 2kb of region centers in 10bp bins. **b)** Aggregate log2 ratios of mean ChIP-seq signals between active and inactive regions for each reporter assay. **c)** Heatmap displaying the area under the curve of log2(active/inactive) signal ratio profiles for each selected factor within ±500bp of promoter-proximal and promoter-distal region centers for each assay.

**Extended Data Figure 7.**
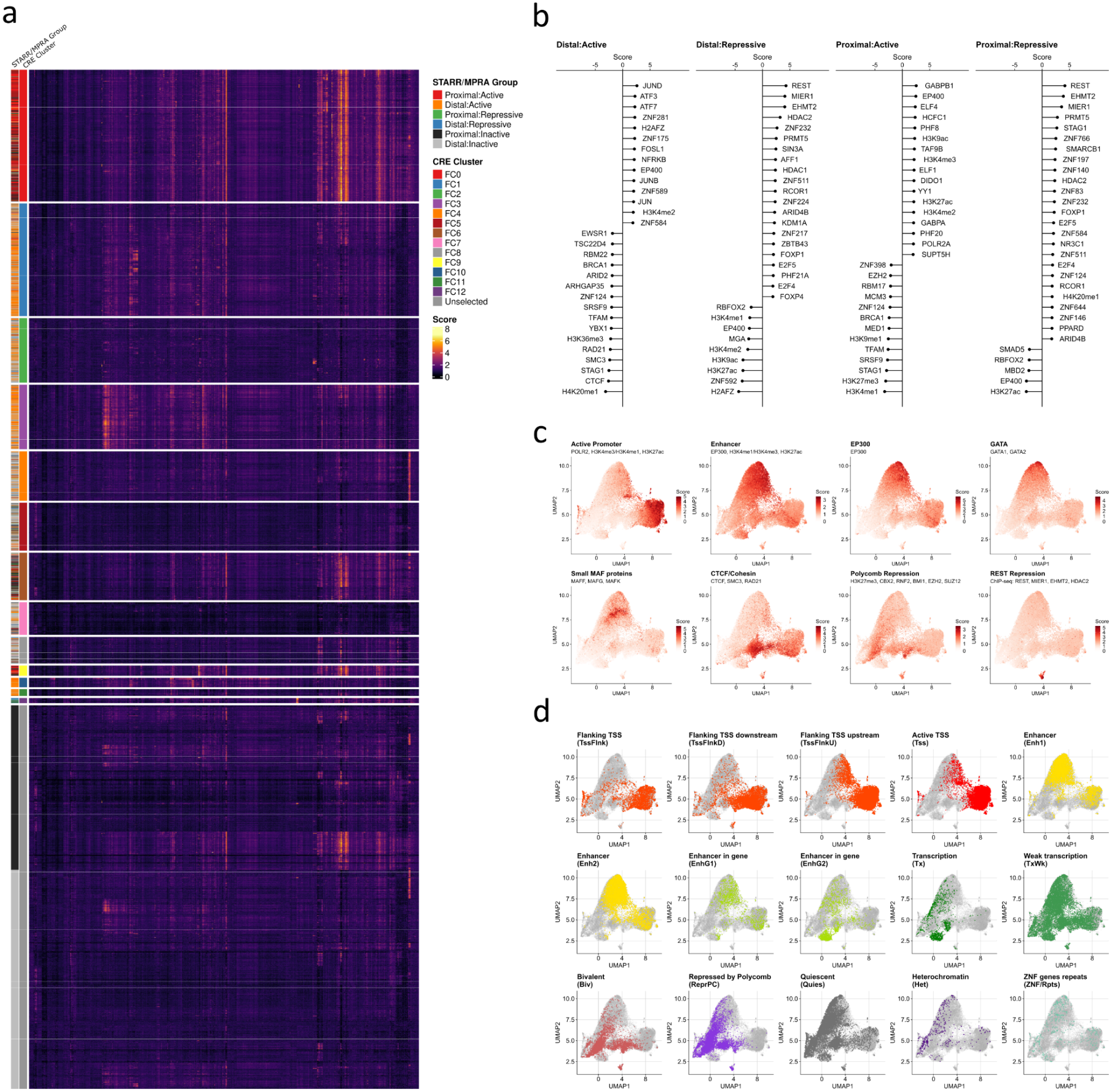
ChIP-seq coverage and enrichment across STARR/MPRA CRE categories and STARR/MPRA/CRISPRi CRE clusters. **a)** Heatmap of ChIP-seq coverage from 522 target enrichments across consensus CREs and inactive open chromatin regions. Consensus CREs were defined by open chromatin regions containing significant regulatory effect in at least two STARR-seq, MPRA or CRISPRi assays. For visualization, only the larger CRE clusters are shown (top 13 of 18 clusters). **b)** Top 20 enriched ChIP-seq factors for each STARR/MPRA CRE category, stratified by promoter proximity and regulatory direction, compared with matched inactive open chromatin regions. **c)** UMAP visualization of consensus CREs was colored by ChIP-seq coverage for selected transcription factors, chromatin regulators and histone modifications, and **d)** labeled by chromatin states determined by ChromHMM (ENCODE v4).

**Extended Data Figure 8.**
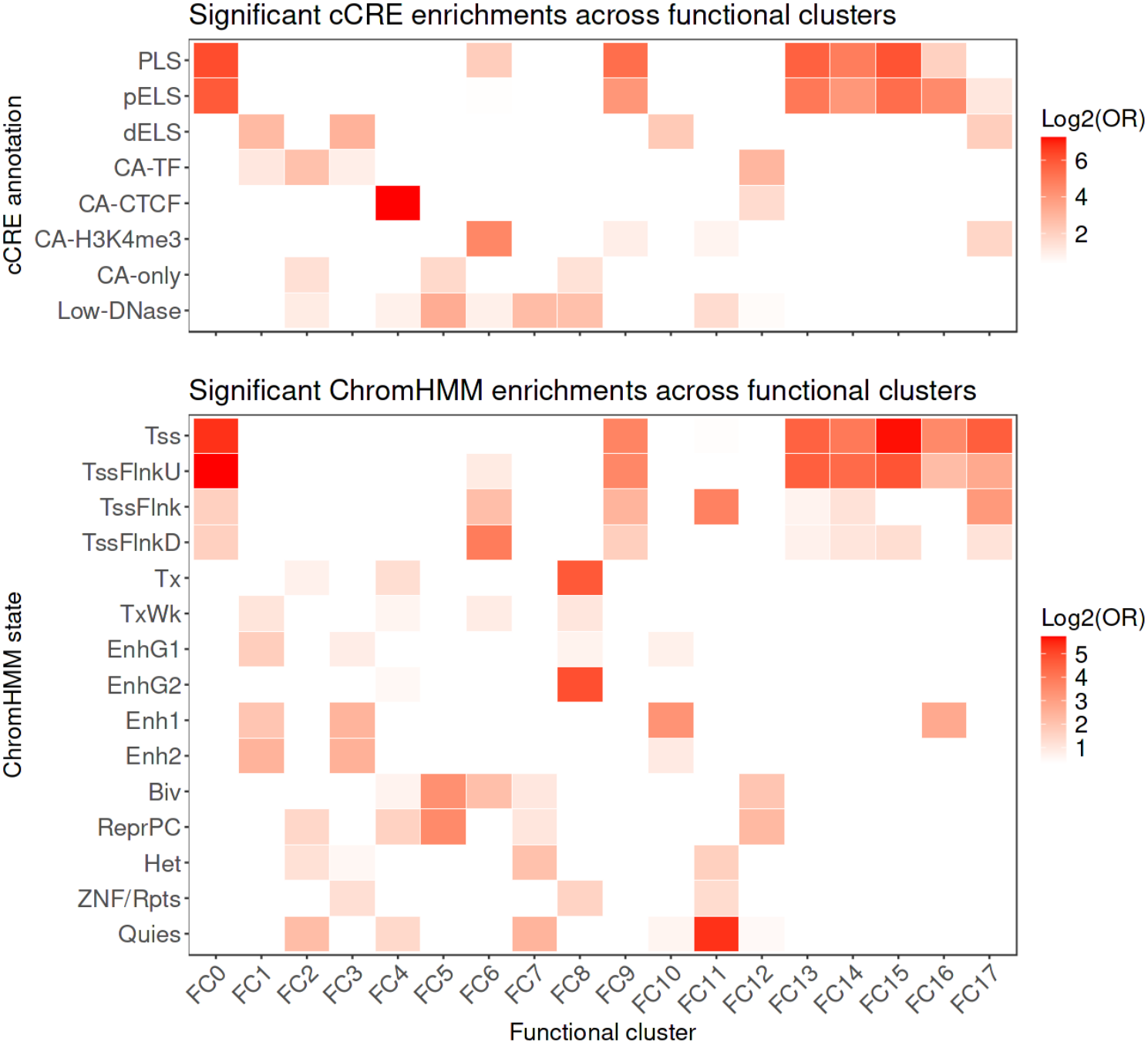
Enrichment of cCRE and ChromHMM chromatin-state annotations across functional clusters. Enrichment was calculated by comparing each functional cluster with all other consensus CREs using Fisher’s exact tests, followed by Benjamini-Hochberg correction. Only significantly enriched annotations (Adjusted P < 0.05) and an odds ratio larger than one are reported. FC0 was strongly enriched for promoter-like cCREs, including PLS (OR = 76.20) and pELS (OR = 60.02), and for active TSS-associated ChromHMM states, including TssFlnkU (OR = 53.31) and Tss (OR = 41.56). These enrichment patterns support its annotation as a promoter-proximal transcription initiation cluster. FC8 was enriched for Low-DNase (OR = 6.16) and CA-only (OR = 2.66) cCREs and was strongly enriched for EnhG2 (OR = 29.69) and Tx (OR = 26.16) ChromHMM states. The enrichment of transcription-associated and genic enhancer states supports transcription elongation and localization within or near transcribed gene regions. FC1 and FC3 were enriched for distal enhancer-like and TF-associated cCREs and active enhancer ChromHMM states. These patterns indicate that both clusters are strongly associated with active distal enhancers. FC6 was enriched for CA-H3K4me3 (OR = 23.96) and PLS (OR = 4.44) cCREs and for TssFlnkD (OR = 14.98), TssFlnk (OR = 4.47), and Biv (OR = 4.37) ChromHMM states. Although FC6 was not enriched for the ReprPC ChromHMM state, its enrichment for bivalent chromatin agrees with the ChIP-seq enrichment for H3K4me3, H3K27me3, and Polycomb factors. Together, these results identify FC6 as a Polycomb-associated cluster with predominantly bivalent and promoter-associated regions. FC12 was enriched for CA-TF (OR = 7.81), CA-CTCF (OR = 3.10), and Low-DNase (OR = 1.41) cCREs and for ReprPC (OR = 4.94), Biv (OR = 3.89), and Quies (OR = 1.42) ChromHMM states. Together with its enrichment for REST and associated co-repressors, these annotations identify FC12 as a REST-associated repressive cluster that retains TF- and CTCF-associated accessible chromatin. FC4 was strongly enriched for CA-CTCF cCREs (OR = 153.28). FC4 also had a mixed ChromHMM profile, with enrichment for ReprPC (OR = 3.07), Quies (OR = 2.69), Tx (OR = 2.41), Biv (OR = 1.60), TxWk (OR = 1.55), and EnhG2 (OR = 1.45). This mixed chromatin-state profile suggests that FC4 contains elements with architectural roles and diverse transcriptional regulatory activities.

**Extended Data Figure 9.**
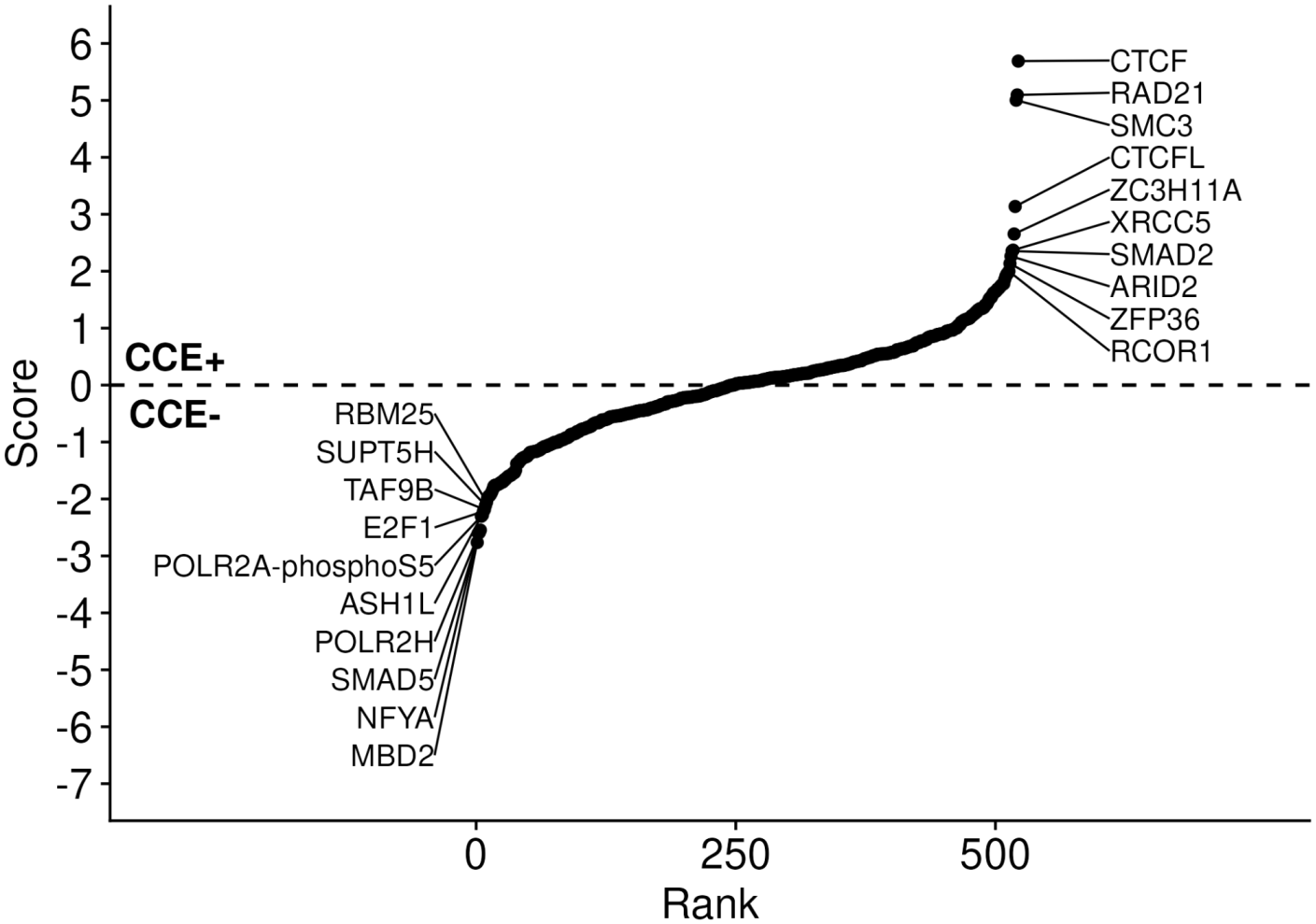
ChIP-seq enrichment in CCE+ and CCE- regulatory elements. Enrichment was calculated by comparing regulatory elements with strong CTCF/cohesin signatures (CCE+) against elements lacking these signatures (CCE-) after matching for chromatin accessibility and GC content. ChIP-seq features were ranked by permutation-test statistics standardized across all tested features. As expected from the classification criteria, CTCF, RAD21, and SMC3 showed the strongest enrichment in CCE+ regions. Additional features with higher ChIP-seq coverage in CCE+ regions included chromatin regulators (e.g., ARID2, HDAC8, and CHD4), transcriptional coregulators (e.g., RCOR1), and histone modifications (e.g., H3K4me1 and H3K9me1). In contrast, features with higher ChIP-seq coverage in CCE- regions included RNA polymerase II subunits (e.g. POLR2H, POLR2AphosphoS5, POLR2A), transcription-associated proteins (e.g. TAF9B and SUPT5H), chromatin regulators (e.g. MBD2 and ASH1L), histone modifications (e.g. H3K4me3), and some transcription factors (e.g. NFYA and SMAD5).

**Extended Data Figure 10.**
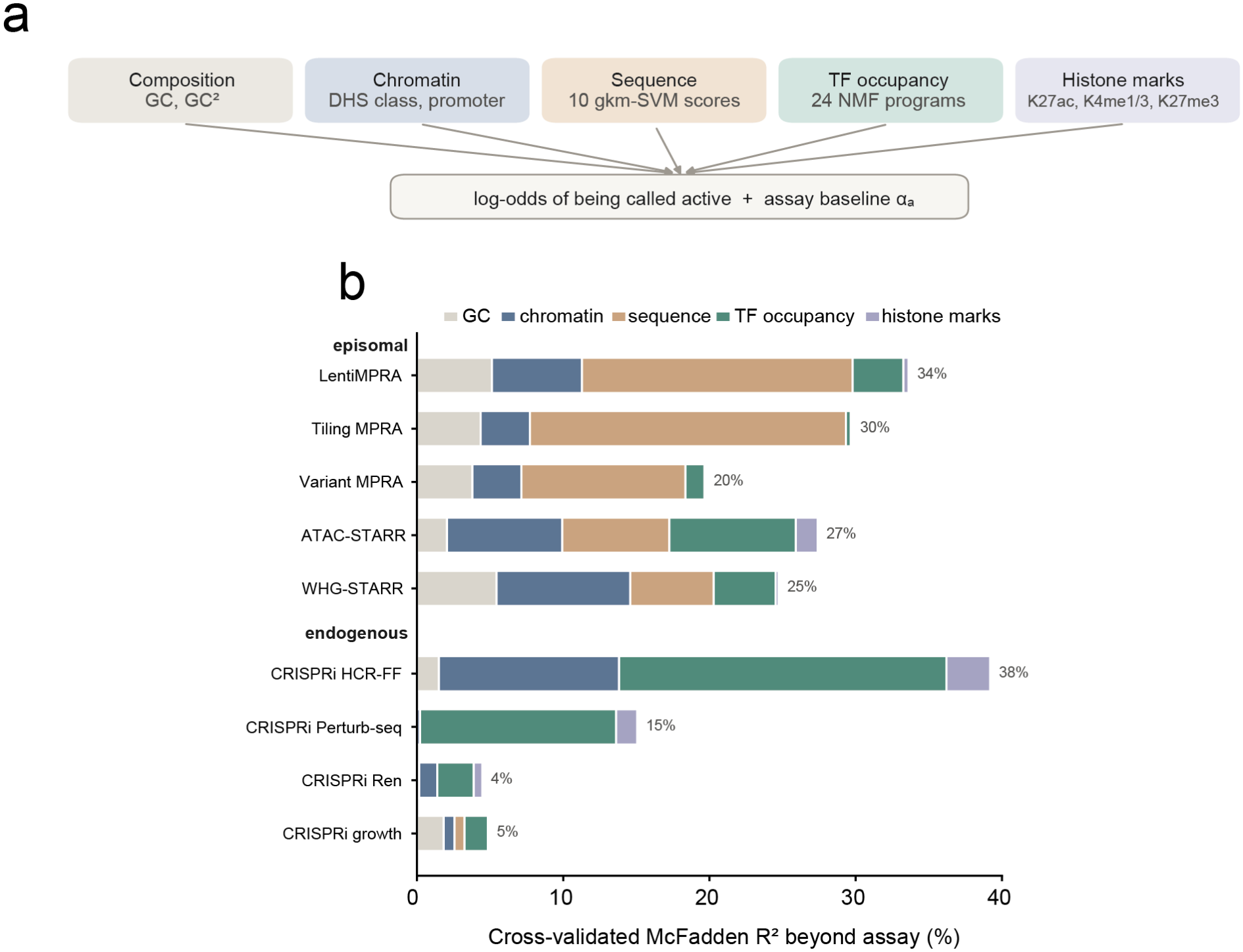
Interpreting regulatory element activity across functional assays using logistic regression. **a)** Model: For each assay, a penalized logistic regression model predicts whether a tested element is called active. Predictors include sequence composition (GC, GC^2^), chromatin context (DHS class, promoter proximity), sequence features (gkm-SVM scores), TF occupancy, and histone modifications. Each assay baseline (alpha) reflects its overall hit rate (Supplementary Table 1). **b)** Contribution of each model component to explaining activity calls. Bars show McFadden R^2^ beyond assay baseline, measured on held-out test elements. Component segments are ordered such that each represents the gain in contribution over those before. Numbers report the total fraction, and the number of active elements for the CRISPR screens.

## Supplementary Tables

**Supplementary Table 1. Summary of the ENCODE Functional Characterization Centers (FCC) Index: elements tested, active, and their overlap with the ENCODE DHS Atlas, SCREEN cCREs and K562 Nuclear Architecture loop anchors.** An element counts toward a DHS or cCRE as tested or active if it overlaps the DHS positional core, or the cCRE, by ≥1 bp. For WHG-STARR-seq, a DHS is tested if its core lies within ≥5 unique input fragments.

**Supplementary Table 2. Activating and repressive regulatory elements identified across K562 reporter assays using a unified processing and analysis pipeline.** Significant regulatory regions were identified across ATAC-STARR-seq, whole-genome STARR-seq, LentiMPRA, and tiling MPRA using the unified peak-calling pipeline described in Zhang et al. (2025). The _A and _R labels indicate activating and repressive regions, respectively, with significant activity in at least one orientation. The _AB and _RB labels indicate activating and repressive regions with significant activity in both orientations. The broader either-orientation calls (_A and _R) were used for the cross-assay comparative analyses in this study.

**Supplementary Table 3. Standardized regulatory activity scores across K562 open chromatin regions.** Standardized scores were calculated across K562 open chromatin regions for ATAC-STARR-seq, whole-genome STARR-seq, tiling MPRA, LentiMPRA, CRISPRi-HCR FlowFISH, CRISPRi-Growth, and ENCODE-rE2G benchmark. Reporter assay scores were calculated by standardizing region-level log2 fold-change values. For CRISPRi assays, guide-level scores were standardized by phenotype and averaged across guides overlapping each ATAC region. Similarly, ENCODE-rE2G regulatory effects were standardized and averaged across elements overlapping each ATAC region. Region accessibility was summarized from the input libraries in ATAC-STARR-seq. Score tables are provided for the ATAC permissive open chromatin set.

**Supplementary Table 4. Coverage of open chromatin regions across K562 functional assays.** The number and percentage of open chromatin regions screened by each assay were calculated for the ATAC stringent and permissive sets (see Methods). Percentages represent the fraction of screened open chromatin regions with significant regulatory calls for each assay. The numbers of significant assay-specific activating and repressive regions identified in either fragment orientation were summarized for each reporter assay. The corresponding percentages indicate the fraction of total assay base-pair coverage.

**Supplementary Table 5. Cross-assay consistent STARR/MPRA cis-regulatory elements in K562 cells.** K562 activating and repressive regions defined using significant activity across the four reporter assays: ATAC-STARR-seq, whole-genome STARR-seq, tiling MPRA, and LentiMPRA. Open chromatin regions were retained if they showed concordant significant activating or repressive activity in at least two reporter assays. These reporter-defined CREs were further classified as promoter-proximal or promoter-distal using a 2 kb distance threshold from the nearest transcription start site.

**Supplementary Table 6. Distribution of cross-assay STARR/MPRA CREs by direction of regulatory activity and TSS proximity.** The numbers of activating and repressive regulatory elements identified by multiple reporter assays were further stratified into promoter-proximal and promoter-distal regions. Promoter proximity was defined using a distance threshold of 2 kb from the nearest transcription start site (TSS).

**Supplementary Table 7. Regulatory direction of cross-assay STARR/MPRA CREs across individual reporter assays.** The number of cross-assay STARR/MPRA CREs with significant activity in each reporter assay and the percentages classified as activating or repressive were calculated.

**Supplementary Table 8. CRISPRi screening of cross-assay STARR/MPRA CREs.** The number of cross-assay STARR/MPRA CREs screened by each CRISPRi assay and the percentages with and without significant effects were calculated. CREs were stratified by regulatory direction in reporter assays and TSS proximity.

**Supplementary Table 9. Association of promoter-proximal repressive elements with gene expression and H3K27me3 in K562 cells.** We compared the proportions of repressive elements with low nearest-gene expression (TPM < 1) or overlapping H3K27me3 peaks against activating elements and regions without regulatory activity. Odds ratios (ORs) and 95% confidence intervals were calculated using Fisher’s exact tests, and *P*-values were adjusted using the Benjamini-Hochberg procedure.

**Supplementary Table 10. Consensus cis-regulatory elements identified across K562 functional assays.** K562 consensus CREs (n = 33,953) were defined from the ATAC overlap open chromatin set as regions with significant regulatory activity in at least two of the seven functional datasets, including STARR-seq, MPRA, CRISPRi, and the ENCODE-rE2G benchmark. For the four STARR-seq/MPRA assays, significant regions were based on Zhang et al. (2025). For the CRISPRi-HCR FlowFISH data, significant regions were defined using CASA peak calls. For the CRISPRi-Growth data, significant regions were identified from the guide-level DESeq2 analysis. For the ENCODE-rE2G benchmark, significant regions were based on the positive regulatory connections in the calibrated benchmark dataset.

**Supplementary Table 11. UMAP coordinates and functional cluster assignments of K562 consensus CREs.** UMAP coordinates and PhenoGraph cluster assignments for the 33,953 K562 consensus CREs. The embedding and clustering were generated from the ChIP-seq coverage score matrix.

**Supplementary Table 12. ChIP-seq enrichment across consensus CRE clusters.** ChIP-seq enrichment was calculated for 522 ChIP-seq targets across 18 consensus CRE clusters. For each target and cluster, we calculated the mean ChIP-seq coverage scores of the tested and matched background CREs, permutation test statistic, standardized enrichment score, and adjusted *P* value.

**Supplementary Table 13. Top 20 ranked ChIP-seq targets in each consensus CRE cluster.** ChIP-seq targets were ranked in descending order of enrichment scores within each cluster. The 20 highest-ranked targets were selected for each cluster. As enrichment scores were standardized within each cluster, some highly ranked targets may not be enriched relative to matched background CREs.

**Supplementary Table 14. Functional annotations and representative ChIP-seq features of K562 consensus CRE clusters.** Potential functional roles, representative ChIP-seq targets, and functional assay activity patterns were summarized for selected consensus CRE clusters. Functional annotations were assigned based on ChIP-seq enrichment profiles.

**Supplementary Table 15. K562 functional characterization datasets used in comparative analyses.** Experimental datasets used for the comparative analysis of regulatory activity in K562 cells were summarized. This includes ENCODE accessions, experimental protocols, associated publications, and sources of processed data.

**Supplementary Table 16. ChIP-seq datasets used in K562 regulatory analyses.** Metadata and accessions are provided for 739 ENCODE experiments covering 522 targets including transcription factors, chromatin-associated proteins, and histone modifications.

**Supplementary Table 17. Datasets used in K562 promoter-enhancer looping analyses.** Metadata and accessions are provided for looping analyses in this study.

## Methods

### Overview of functional characterization assay designs in human and mouse

Functional characterization assays have many different designs (Box 1). In particular, high-throughput reporter assays typically measure regulatory activity either in a plasmid or integrated into a different genomic location, whereas CRISPR screens perturb elements in their endogenous location.

Both approaches quantify the regulatory activity of DNA fragments placed near a representative promoter and target gene. The major differences are that STARR-seq assays DNA sequences (i) from fragmented genomic DNA that are (ii) cloned into the 3’ UTR of the reporter gene, whereas MPRA typically assays (i) synthesized DNA sequences that are (ii) cloned upstream. In both assays, regulatory activity is estimated with high-throughput sequencing. STARR-seq quantifies expression of the assayed DNA fragment directly by counting unique transcript alignments, whereas MPRA quantifies expression of a DNA barcode indirectly linked to the reporter gene.

ENCODE used two major classes of CRISPR screens. In genome editing assays, the genome sequence is directly modified by using CRISPR/Cas9 endonuclease to create a double strand break at the genomic target and allowing error-prone repair via nonhomologous end joining to create short insertions and deletions at that site. In epigenome editing assays, chromatin state is instead modified, leaving the DNA sequence unchanged. To do so, an enzymatically inactive dCas9 is fused to a protein domain that alters the local chromatin state, and that fusion protein is targeted to specific genomic loci. For example, fusions of dCas9 to the krüppel associated box (KRAB) domain can inhibit nearby regulatory elements; while fusions of dCas9 to the histone acetyltransferase domain of P300 can activate nearby regulatory element activity.

In transgenic assays, a construct containing the candidate regulatory element and a lacZ reporter gene are integrated into the genome of a mouse embryo. Expression of the transgene is then measured across mouse tissues at embryonic day 11.5. The transgenic reporter assays allow for observing tissue-specific patterns of regulatory element activity in vivo, but at much reduced scale compared to high-throughput reporter assays and CRISPR screens.

### Functional Characterization Center Enhancer calls

#### ENCODE Portal Enhancer Calling

For the ENCODE FCC Catalogue in Part 1, regulatory activity was taken directly from the enhancer calls on the ENCODE portal deposited by each lab. For Tewhey lab MPRAs, elements were active at log_2_ fold change ≥ 1 and Bonferroni-adjusted p ≤ 0.01 within each element file^24^. For Ahituv lab lentiMPRA, elements were considered active if above the 95th percentile of the library’s negative controls and at least twofold above their median^11^; libraries without usable negative controls were counted as tested only, and saturation-mutagenesis libraries were not called at the element level. For STARR-seq, we tabulated the lab calls in the activating direction. WHG-STARR-seq peaks (Reddy lab K562 and A549 data called with CRADLE^59^, effect > 0 ; WHG-STARR (White lab) were called with STARRpeaker q < 0.05, effect > 0 ^60^.

K562 ATAC-STARR-seq csaw windows constrained to MACS2 peak calls of input library with q < 0.05 and log fold change > 0; mouse ATAC-STARR-seq regions with FDR < 0.01 and log fold change > 0; CAP-STARR-seq reproducible peaks within the capture panel; and eSTARR-seq element calls. Calls in the repressive direction, and the broad glucocorticoid-ligand peaks from A549 cells, were kept separate and excluded from all totals.

For CRISPR screens, we accessed ENCODE portal hit files and used element-level results. For screens without these, we used the cis-regulatory elements of Yao et., al. (2024) ^26^ that fell within the screen’s tested elements. For the Gersbach and Reddy lab K562 growth screen, elements were active if their top guide had FDR < 0.05^29^; for Gasperini et al.^28^, we used the significant element–gene pairs provided by the CRISPR-E2G training set^27^; for the Shen lab neuronal tiling screens we took RELICS^61^ functional elements; and for the mouse Th17^18^ and Treg *Tnfrsf18^26^* screens, elements with at least one guide at DESeq2 adjusted *P* < 0.05.

To count active elements, we matched lab based enhancer calls to that assay’s tested elements. When calls were reported for tested elements themselves (MPRA oligos, eSTARR-seq elements, and most CRISPR element files) When at least 50% of an assay’s calls matched a tested element at ≥ 90% reciprocal overlap (MPRA oligos, eSTARR-seq and most CRISPR element files), the matched elements were counted. Otherwise, a tested element was counted if a call overlapped it by at least 1 bp, except where single calls spanned several tested elements (tiled guides, paired-guide deletions), in which case the calls themselves were counted. For CRISPR, matching was done per screen against that screen’s own tested elements, and the results were combined. An element was considered active if it was active in any experiment, assay or cell type.

#### DHS Atlas and cCRE Coverage

For genome-wide STARR-seq, a DHS^13^ or cCRE^1^ was considered tested if its core or element coordinates were covered by ≥5 unique input library fragments. For targeted designs, (MPRA, ATAC-STARR, CAP-STARR, eSTARR and CRISPR screens) a DHS or cCRE was considered tested if it overlapped ≥1 tested element by ≥1 bp. Each DHS or cCRE was counted once across all targeted assays, and the total tested sequence footprint is the sum of the length for all merged elements.

### K562 functional characterization datasets

#### Overview of datasets and assay coverage

We compiled K562 functional characterization data from four high-throughput reporter assays (tiling MPRA, LentiMPRA, whole-genome STARR-seq and ATAC-STARR-seq) and two CRISPRi-based perturbation assays (CRISPRi-Growth and CRISPRi-HCR-FlowFISH). We additionally included the ENCODE-rE2G CRISPR enhancer-gene benchmark dataset. The corresponding ENCODE accessions, experimental protocols and original publications are summarized in Supplementary Table 15.

The assays differed substantially in experimental scale, genomic coverage, and the number of regulatory regions identified (Supplementary Table 3). ATAC-STARR-seq and whole-genome STARR-seq assayed approximately 1.16 billion and 329 million unique input fragments, respectively. In MPRA, synthesized 200-bp genomic elements were tested primarily at DNase hypersensitive regions in LentiMPRA and tiled across regions including FADS, MYC, GATA1, LMO2, HBE1, RBM38, HBA2, and BCL11A in tiling MPRA. After preprocessing, 225,949 synthesized oligos in LentiMPRA and 209,093 tiled oligos in tiling MPRA were included in the downstream analysis. For CRISPRi-based screens, CRISPRi-Growth used 1,092,166 gRNAs targeting 111,702 DNase hypersensitive regions to measure effects on cell fitness. CRISPRi-HCR-FlowFISH used 353,352 gRNAs across selected genomic regions for 20 target genes to measure effects on gene expression.

#### Tiling MPRA

Tiling MPRA libraries were constructed using the MPRAv3 library generation protocol and assayed in K562 cells. Three tiling MPRA libraries targeting the FADS locus (OL13; Reilly et al., 2021), the GATA1 and MYC loci (OL43), and the LMO2, HBE1, RBM38, HBA2, and BCL11A loci (OL45) were included in our analysis. The corresponding RNA output experiments are available through ENCODE under accessions ENCSR394HXI, ENCSR917SFD, and ENCSR363XER, respectively.

#### LentiMPRA

LentiMPRA experiments in K562 cells were performed as described in Agarwal et al. (2025). We used the large-scale K562 LentiMPRA dataset, which included sequences from candidate promoters and enhancers. The corresponding experimental dataset is available through ENCODE under accession ENCSR382BVV.

#### Whole-genome STARR-seq

Whole-genome STARR-seq (WHG-STARR-seq) experiments in K562 cells were performed following the experimental protocol available through the ENCODE portal (Supplementary Table 15) and described in Dura et al. (2025). The RNA output data used in our analysis are available through ENCODE under accession ENCSR661FOW, and the DNA input data are available under accessions ENCSR870PYS and ENCSR009QZL.

#### ATAC-STARR-seq

For ATAC-STARR-seq, DNA fragments from accessible chromatin in K562 cells were obtained using Omni-ATAC^62^ and used to construct the STARR-seq reporter library. Experimental protocols for input library construction, K562 transfection and RNA output library preparation are provided in Supplementary Table 15. The corresponding RNA output experiment and DNA input library are available through ENCODE under accessions ENCSR312UQM and ENCSR886XNQ, respectively.

#### CRISPRi-Growth

CRISPRi-Growth experiments in K562 cells were performed as described in Klann et al. (2021). The screen measured the effects of CRISPRi perturbations at DNase I hypersensitive sites on cell proliferation. The corresponding CRISPRi-Growth experiment and control are available through ENCODE under accessions ENCSR162HMH and ENCSR625TAF, respectively.

#### CRISPRi-HCR-FlowFISH

CRISPRi-HCR-FlowFISH experiments in K562 cells were performed as described in Reilly et al. (2021) and Yao et al. (2024). The screens measured the effects of CRISPRi perturbations on the expression of 20 genes using gRNA libraries designed to tile either genomic intervals (full tiling) or DNase I hypersensitive sites (peak tiling). The corresponding ENCODE accessions and experimental protocols for each screen are listed in Supplementary Table 15.

#### ENCODE-rE2G benchmark data

We used the ENCODE-rE2G CRISPR benchmark dataset used to train the ENCODE-rE2G model from Gschwind et al. (2026). The dataset comprised experimentally tested element-gene pairs compiled and reanalyzed from multiple CRISPR perturbation screens in K562 cells.

### Comparative analysis of regulatory activity across functional assays

#### Definition of open chromatin regions

To enable comparisons across assays with different experimental designs and genomic coverage, we restricted the analysis to open chromatin regions, because most assays were designed to test, enrich for, or prioritize regulatory activity within accessible chromatin. Open chromatin regions were defined from MACS peak calls generated from the ATAC-STARR-seq input libraries. Peaks were called separately for each of the six technical input replicates.

To aggregate accessible regions across six input library replicates, we generated two ATAC peak sets with different thresholds. The ATAC permissive set was defined as the union of all base pairs covered by a peak in at least one replicate, representing the full extent of accessible regions detected across replicates. The ATAC stringent set was defined as the intersection of base pairs covered by peaks across all replicates, representing a higher-confidence set of accessible regions. These open chromatin region sets were used as the base regions for downstream analyses of functional characterization assays. The union set was used for broad cross-assay comparisons to maximize the number of accessible regions included in the analysis. For the final consensus CRE set with the more stringent overlap.

The ATAC union set was also used for robustness checks of downstream analyses, such as evaluating the UMAP projection based on ChIP-seq coverage was sensitive to the choice of open chromatin region set.

#### Calculating effect sizes at open chromatin regions across assays

Effect sizes were quantified for each open chromatin region across reporter assays and CRISPRi-based screens. For the high-throughput reporter assays, including ATAC-STARR-seq, whole-genome STARR-seq, and tiling MPRA, RNA and DNA fragments or associated barcodes for sequences mapping within each open chromatin region were counted. We applied DESeq2 to those RNA and DNA counts to estimate the log_2_ fold change of the RNA/DNA ratio for each open chromatin region. To acquire the effect sizes of lenti-MPRA, the log_2_ RNA/DNA fold change values in K562 cells were obtained from Agarwal et al. 2025. For CRISPRi-based screens the ENCODE CRISPRi-FlowFISH and CRISPRi-Growth, effect sizes were calculated from gRNA counts recovered from the enriched populations of each measured phenotype (sorted bins for CRISPR-FlowFISH; survival for CRISPRi-Growth). The resulting CRISPRi effect sizes and ENCODE-E2G calculated effect sizes were z-score normalized and region-level estimates were calculated by averaging signal overlapping each open chromatin region.

#### Rank-based comparison of regulatory activity across assays

To compare reporter assay activity and CRISPRi effects, we selected open chromatin regions screened by all four reporter assays (n = 1,237). Reporter activity was rank-normalized within each assay. Regions were ordered by their mean rank across reporter assays. CRISPRi effect sizes and region accessibility scores were then overlaid for comparison. For visualization, regions not screened by CRISPRi were assigned zero in the CRISPRi tracks.

To highlight regions spanning high, intermediate, and low regulatory activity, We first selected the top and bottom five regions from each reporter assay and CRISPRi screen and then filtered them to retain regions with an absolute Z-score greater than 1.

#### Identification of significant regulatory effects

Significant regulatory effects were identified using peak-calling or significance-calling procedures dependent on each assay’s design: For high-throughput reporter assays (ATAC-STARR-seq, whole-genome STARR-seq, tiling MPRA, and LentiMPRA), significant regulatory regions were obtained from the enhancer-calling pipeline reported in Zhang et al. (2025)^12^. This pipeline adapts the limma-voom framework to quantify log_2_ RNA/DNA ratios and identifies significant activating and repressive regulatory elements using dataset-specific thresholds calibrated against negative controls.

For CRISPRi-based perturbation screens, CRISPRi-HCR FlowFISH significant regions were identified using CASA^22^, CRISPRi-Growth significant effects were identified by applying DESeq2 to guide-level cell fitness phenotypes, and ENCODE-rE2G significant effects were obtained from Gschwind et al. (2026)^27^. Across readouts, an open chromatin region was defined as CRISPRi-significant if it overlapped at least one gRNA with an FDR-corrected significant effect.

#### CRISPRi prediction using STARR/MPRA scores

To evaluate the extent to which high-throughput reporter assays (STARR-seq and MPRA) could predict regions with strong CRISPRi perturbation effects, we performed logistic regression analysis on shared open chromatin regions in K562 cells across compared assays.

For each CRISPRi assay (CRISPRi-HCR-FlowFISH and CRISPRi-Growth), we defined “positive hits” as regions in the top 1-10% of absolute effect sizes (z-scores for CRISPRi-FlowFISH and CRISPRi-Growth). Using this quantile-based cutoff definition, regions were binary-labeled as “hit” (1) or “non-hit” (0) for each threshold. Predictor variables included normalized effect sizes from each reporter assay. ATAC-seq accessibility is used as a baseline covariate. Logistic regression models were set as follows:

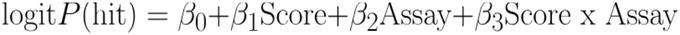

To account for the correlation of shared regions screened across different assays, model coefficients were estimated to use generalized linear models with robust standard errors (sandwich estimator)^63^. Odds ratios (OR) were reported with 95% confidence intervals, and statistical significance was assessed via likelihood ratio tests (LRT) comparing nested models, with p-values and adjusted for multiple testing using the Benjamini-Hochberg procedure. Predictive performance was further evaluated using receiver operating characteristic (ROC) curves and area under the ROC curve (AUROC), computed across the full range of reporter assay scores.

To test whether reporter activity improved predictive power beyond accessibility alone, we compared logistic regression models containing both reporter activity score and chromatin accessibility to models of just accessibility. Model improvement was quantified using partial McFadden pseudo-R² relative to the ATAC-only model and tested using likelihood ratio tests.

#### Defining proximal/distal active and repressive cis-regulatory regions using STARR/MPRA assays

To identify transcriptional activating or repressive elements from high-throughput reporter assays, we applied an assay-voting strategy across ATAC-STARR-seq, whole-genome STARR-seq, tiling MPRA, and LentiMPRA in K562 cells. Open chromatin regions were considered STARR/MPRA CREs if they were supported by significant activity in at least two reporter assays with concordant regulatory direction. CREs were further stratified by distance to the nearest transcription start site, yielding four regulatory categories: promoter-proximal activating, promoter-distal activating, promoter-proximal repressive, and promoter-distal repressive CREs. Promoter-proximal was defined as <2kb from the TSS. The resulting set was used for between-assay comparisons and genome annotation.

#### Defining consensus cis-regulatory elements using STARR/MPRA/CRISPR assays

To define the consensus set of cis-regulatory elements, we retained open chromatin regions if they were supported by significant regulatory effects in at least two of the seven K562 functional datasets, regardless of regulatory direction. The resulting consensus CRE set was used for downstream UMAP embedding and clustering analyses based on ChIP-seq coverage across transcription factors and histone modifications.

### Sequence-based modeling of regulatory activity

#### Data preprocessing

For each dataset, we divided the sequences into 5 cross validation sets based on chromosome. (CV1: 1, 3, 6; CV2: 2, 8, 9, 16; CV3: 4, 11, 12, 15, Y; CV4: 5, 10, 14, 18, 20, 22; CV5: 7, 13, 17, 19, 21, X). This split was chosen to yield equal total base pairs in each split as much as possible. We followed our standard analysis procedures previously optimized for predicting MPRA activity^64–67^. We truncated sequences longer than 300 bp by centering the sequences and removing the flanking sequences. We also divided the datasets into promoter and distal sets based on distance from the TSS (>2kb).

#### Classification using gkmSVM

For classification, we selected the top 1000 sequences (in terms of log fold change) from each split as the positive (active) set, and sampled an equal sized negative set of GC- and repeat-matched genomic background sequences.

The lsgkm package https://github.com/Dongwon-Lee/lsgkm was used for training using default settings (gkmtrain -l 11 -k 7 -t 2). We trained on four cross validation splits at a time and tested on the remaining split, and averaged the AUROC to determine performance. We extracted motifs by using gkmPWMlasso set to 20 motifs and using combined_db_v4.meme as the PWM database.

#### Regression using gkmSVR

All the sequences were used for regression to predict log fold changes. We used the lsgkm package to train regression models (gkmtrain-svr -l 11 -k 7 -t 2). We trained on four cross validation splits at a time and tested on the remaining split, and averaged the correlation of the predicted log fold change with the actual to determine performance. We extracted motifs by using gkmPWMlasso set to 20 motifs and using combined_db_v4.meme as the PWM database.

### Chromatin profiling of active and inactive regions across genome-wide reporter assays

#### Selection of active and inactive regions and profiling of selected ChIP-seq targets

Deeptools plotHeatmap to compare the genomic context in ATAC-STARR-seq, LentiMPRA and Whole Genome STARR-seq at various Transcription Factors (TFs), Histone modifications and FCC data in K562. Genomic contexts at active and inactive regions of each assay were recovered and compared. For each assay, active regions are 5,000 randomly selected enhancer regions from the pool of regulatory elements identified using the uniform processing pipeline. This common pipeline produces inactive bins which are 100 bp regions with a 10 bp sliding window that do not show significant differences in regulatory activity. From these, regions which are differentially accessible with a log fold-change close to zero (|logFC|<= 0.5) were selected. From this set, 5,000 regions were chosen, ensuring that the GC content matched that of the set of 5,000 active regions. These are the inactive/background regions used for the comparisons. Bigwig files with p-values from ENCODE were used to extract the genomic signal in these regions. The computeMatrix function from the deepTools3 package was used to create a data matrix of genomic scores for a collection of TFs, Histone marks and functional characterization data (FCC data). The computeMatrix function was run in Reference-point mode which calculates the genomic scores relative to a point, in this case the center of each region (midpoint of each entry in the BED files). Other flags used include --skipZeros to filter the region bed files for zero values --beforeRegionStartLength and --afterRegionStartLength as 2000 to restrict the referencepoint region to +/-2kb of the midpoint. Finally, the heatmaps were created from these data matrices using the plotHeatmap function with default arguments.

#### Comparison of ChIP-seq signal profiles

Profile plots enable us to understand the chromatin context of active/repressed and inactive elements detected by each FCC assay type by using the ChIP-seq profiles of bound transcription factors and histone post-translational modifications. We calculated ChIP-seq signal coverage in the +/-2kb region of each functional element using deeptools computeMatrix. For each FCC assay type, we calculated the mean enrichment of TF or histone modification abundance in the active over inactive enhancer calls, applying a pseudo-count value to stabilize low abundance signal and smooth the curve. This value was calculated from the maximum genomic score from the computeMatrix for that specific TF/Histone mark/FCC data in each assay.

Mean signal value of active over inactive set is calculated at every 100bp region in the +/-2kb region. This calculation is done for all the three assays and a pseudo-count value is added to the above equation to smooth the curve. The pseudo-count calculated is the maximum genomic score value from the computeMatrix for that specific TF/Histone mark/FCC data in each assay.

#### Summarization of ChIP-seq profiles by promoter proximity

The set of 5000 active and inactive regions for each functional characterization assay were annotated as promoter or distal using the annotatePeak function from the ChIPseeker package in R Bioconductor. Each class was split by the active and inactive set for each FCC assay. We then plot the aggregate ChIP-seq signal coverage for all regions ±2kbp from the the summit of each functional element. To estimate factor abundance, we calculated the area under the curve (AUC) for each ChIP-seq factor coverage plot, and summarized that abundance as a heatmap for each assay class.

#### Comparison of sequence-based motif scores and ChIP-seq signals

Scatterplots are used to compare the predictions from the sequence models with the ChIP-seq signal for TFs from the genomic-context analysis for the promoter and distal regions of each assay type. Scores of predicted motifs from the SVR models normalized to a scale of 0-1 are used as the Y-axis while the total ChIP-seq signal for the corresponding TF calculated from the Profile plots scaled to a range of 0-1 is used as the X-axis.

#### Logistic regression model of *cis*-regulatory activity

Activity calls were taken from the FCC analysis tables (FCI) for K562 (n =1,077,953 unique elements). Each element for each assay was assigned the following features: GC content, chromatin state, sequence contribution (gkmSVM), TF binding programs, and histone modification enrichments.

GC content was calculated via the fraction of GC nucleotides within the 300bp region, z-scored. We also included GC^2^ as the effect of GC content on activity was nonlinear.

Chromatin context was calculated by assigning each element one K562 DHS class: Core, Variable, DHS closed in K562, or not a DHS. Elements within 1kbp of a TSS were marked as promoter-proximal. CRISPRi elements were padded with +/- 500bp

Sequence was calculated by scoring each element with the 10 gkm models trained in Figure 3. Elements overlapping a model’s training regions were scored with the cross validation fold that excluded those regions such that no model had seen it. Scores were z-scored.

TF occupancy. We performed non-negative matrix factorization of the ENCODE K562 ChIP-seq datasets, using 289 of 510 non-histone targets with at least 0.5% of regions at ≥2-fold enrichment over the target’s median. We landed on 24 stable co-binding programs. Each element was assigned usage scores for each program, z-scored.

Histone Marks. Enrichment for H3K27ac, H3K4me1, H3K4me3 and H3K27me3 in K562, z-scored.

For each assay subclass we fit a separate logistic regression model to ask what features explain element activity. Feature families were added one at a time (GC, chromatin context, sequence, TF occupancy, histone marks), and we report the gain in McFadden R² at each step over the assay baseline. R^2^ was measured on elements the model had not previously seen. Because tiling designs had overlapping fragments of the same region, we split the data into 2kbp bins rather than by element, so a tile and its overlapping neighbour are never split into training and test sets.

### Chromatin-context characterization of cis-regulatory elements

#### Calculating ChIP-seq coverage at open chromatin regions

To characterize the chromatin context of open chromatin regions, we quantified ChIP-seq signal across K562 ENCODE datasets for transcription factors, chromatin regulators, and histone modifications. For each ChIP-seq experiment, fold-change signal tracks were obtained from ENCODE and used to calculate region-level coverage across open chromatin regions. ChIP-seq coverage was summarized for each region by calculating the average fold-change signal. The resulting mean fold-change values were then log_2_-transformed with a pseudo-count of one. The resulting ChIP-seq coverage matrix across open chromatin regions was used for ChIP-seq enrichment analyses, UMAP embedding, PhenoGraph clustering, and functional annotation of CREs and CRE clusters.

#### Visualization of consensus *cis*-regulatory elements with UMAP

We applied UMAP^68^ to the log_2_-transformed ChIP-seq coverage matrix of the consensus *cis*-regulatoy elements. The ChIP-seq coverage matrix was generated from K562 ENCODE datasets, including ChIP-seq profiles of transcription factors, chromatin remodeler and histone modification. UMAP was performed using Euclidean distance with the number of nearest neighbors as 70. The resulting embedding was used to visualize functional assay effect sizes, ChIP-seq signals, ENCODE chromatin states, and cluster assignments across consensus *cis*-regulatory elements.

#### Clustering of consensus cis-regulatory elements with PhenoGraph

To identify discrete chromatin-context groups among consensus cis-regulatory elements, we applied PhenoGraph clustering^69^ to the ChIP-seq coverage matrix generated from K562 ENCODE datasets. PhenoGraph clustering was performed with the number of nearest neighbors as 70.

For both UMAP embedding and PhenoGraph clustering, we evaluated multiple neighborhood sizes and selected 70 neighbors because the major embedding structure and cluster annotations were stable across nearby parameter settings. PhenoGraph was used to construct a nearest-neighbor graph among regions based on similarity in transcription factor, chromatin regulator, and histone modification occupancy profiles, followed by community detection to define CRE clusters. The resulting cluster assignments were visualized on the UMAP embedding and used for downstream analyses including ChIP-seq enrichment, functional assay effect sizes, and regulatory module annotation.

#### Enrichment analysis to test ChIP-seq coverage

To identify transcription factors, chromatin regulators, and histone modifications enriched in each CRE group, we compared ChIP-seq coverage between each tested CRE group and comparison-specific background regions. Tested groups included STARR/MPRA-defined promoter-proximal activating, promoter-distal activating, promoter-proximal repressive, and promoter-distal repressive CREs, as well as consensus CRE clusters identified by PhenoGraph.

Background regions were selected according to the comparison being performed. For STARR/MPRA-defined proximal and distal regulatory categories, each tested group was compared against inactive open chromatin regions with the same TSS-proximity group. Thus, promoter-proximal activating and repressive CREs were compared against promoter-proximal inactive regions, whereas promoter-distal activating and repressive CREs were compared against promoter-distal inactive regions. For consensus CRE clusters, each cluster was compared against the remaining consensus CREs not assigned to that cluster.

For each ChIP-seq feature, enrichment was quantified by comparing the log_2_-transformed mean fold-change signal in the tested group against its corresponding background. To account for differences in chromatin accessibility and GC content, background regions were matched to tested regions using propensity score matching^70^. Permutation tests of ChIP-seq coverage were performed with 10,000 iterations. The resulting enrichment statistics were standardized across all ChIP-seq targets, and p-values were adjusted across tested ChIP-seq features using the Benjamini-Hochberg procedure for multiple-testing correction.

### Promoter-enhancer interaction analysis

To perform a series of annotation tasks for genomic intervals regarding their overlap status for ChIP-seq peaks of CTCF, SMC3, RAD21, POLR2A, transcription start sites (TSS), and consensus cis-regulatory elements defined in this study, we first partitioned hg38 genome assembly (chr1-22 and chrX) into 2kb bins, removing bins that overlap ENCODE blacklist regions from consideration. For each peak type or region annotation under consideration, we labeled bins as overlapping, adjacent to an overlapping bin, or distal (not overlapping or adjacent). For K562 ChIP-seq datasets, we used IDR thresholded peaks, and for K562 ATAC-seq, we used pseudoreplicated peaks from ENCODE Portal. Bins were called as cohesin-overlapping if they overlapped RAD21 or SMC3 ChIP-seq peak. Enhancer regions used in this analysis are the activating elements from the consensus cis-regulatory elements presented in this study. For promoters, we used GENCODE v29 TSSs, defining promoter bins as those containing at least one TSS. A TSS was defined as in the bin if there was at least 1bp overlap between TSS and the bin. Using ENCODE K562 RNA-seq data, we defined each bin as high expression if the summed TPM of genes whose TSS was in the bin was above the 95th percentile of background distribution derived from TPM sum of bins annotated as POLR2A-distal, reasoning that POLR2A distal bins contain inactive genes. Other bins were annotated as low or no expression. To further ensure the downstream gene body of the TSS in question is covered by active transcription readout, as measured by RNA-seq, we defined an downstream / upstream (ds/us) score for each TSS using the RNA-seq unique reads signal from the TSS’s own strand 1kb downstream to 1kb upstream. The ds/us score was based on the mean per-base signal over the 1kb windows, with bases having no coverage counting as 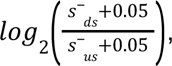 where 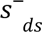 and 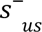 are the downstream and upstream mean signal. Bins were called as having a “high” ds/us score if they were above the 95th percentile of background TSSs; with the background distribution derived from low expression, POLR2A-distal bins.

We further annotated bins based on their enhancer, promoter and ATAC-seq peak overlap status. We defined 2kb bins overlapping an active enhancer from the consensus set as enhancer bins. Enhancer bins that were TSS-distal were called as enhancer-only bins to focus on distal enhancers. Bins that overlapped POLR2A ChIP-seq peaks, had high expression status as defined above, and overlapped a TSS with a high ds/us score were called as transcribed-promoter bins. We called TSS bins as “constitutively expressed” if they contained a promoter labeled as “constitutive” by the Human Protein Atlas^71^, and otherwise as “non-constitutively expressed.” Bins overlapping an ATAC-seq peak and that were both enhancer- and TSS-distal were called as ATAC-only bins.

We next sought to pair enhancer-only and ATAC-only bins with distal promoter bins in order to investigate Hi-C contact frequencies between these pairs. We defined two sets of pairings, either promoter-enhancer only pairs as defined by a pairing of two bins one containing an active promoter and the other being an enhancer-only bin. We performed a similar ATAC-only and promoter pairing. To filter for pairs in which the two bins were at a tractable distance for metalooping analysis, we defined distance between the two paired bins as the center-center distance, or 0 if they overlapped, and kept only pairs in which the distance between a pair of bins was between 30kb and 1Mb. We called pairs as “CTCF+ cohesin+” (CCE+) if both bins overlapped CTCF and cohesin, or as “CTCF- or cohesin-” (CCE-) if at least one of the two bins was distal from CTCF, cohesin, or both, and neither bin was adjacent to a CTCF or cohesin peak. We excluded pairs for CTCF or Cohesin adjacent pairs to ensure clear separation from CTCF and Cohesin peaks.

In order to account for potential Hi-C interaction differences between ATAC-only and enhancer-only bin at each promoter and to control for differences in the number of ATAC peaks and enhancers at each promoter, we developed a matching procedure to weight the contribution of ATAC-only and enhancer bins (“partner bins”) near each promoter to pileup analysis. This matching procedure was based on assigning all ATAC-only and enhancer bins to distance, accessibility, and topologically associated domain (TAD)-based strata. For distance, we used three ranges of distance between the promoter and partner bin (30kb-100kb, 100kb-300kb, 300kb-1Mb). For stratification of ATAC-seq signal, we stratified by ATAC signal, defined by signalValue column from the ATAC-seq peak files, broken into terciles within promoter and CCE categories. For TADs, whose definitions were obtained from the matching ENCODE K562 in-situ data, we stratified by whether the partner and promoter bin were in the same TAD or not. If a matching procedure for a given promoter in a specific stratum only contained promoter-enhancer only pairings or promoter-ATAC-only pairings, those promoters were dropped from the metaloop analysis in that stratum.

In order to perform metaloop analyses between promoter-enhancer pairs and promoter-ATAC-only pairs, we used the SCALE-normalized ENCODE K562 in-situ Hi-C contact matrix at 2kb resolution. We limited analysis to pairs with non-constitutively expressed promoter bins to focus the analysis on genes that exhibit more K562 expression patterns. Due to potential imbalance of abundance between enhancer bins and ATAC-only bins in a given stratum for a given promoter, we devised a weighting scheme so that the more abundant category can be properly downweighted or upweighted. For each matching strata of each promoter contributing to a metaloop, we assigned a weight of 1 to each enhancer bin and an equal total weight divided equally over the matched ATAC-only bins, so that *w_i_* = 1 for an enhancer-only partner and *w_i_* = *n_E_*_,*s*_/*n_A_*_,*s*_ for an ATAC-only partner in stratum *s*, where *n_E_*_,*s*_ and *n_A_*_,*s*_ are the numbers of enhancer-only and ATAC-only partner bins of that promoter in that stratum.

To obtain metaloop plots, where many Hi-C submatrices centered on a given promoter-enhancer pairing are obtained and aggregated, we calculated the normalized interaction frequencies for each 11x11 Hi-C submatrix, this matrix covers 10kb flanks around the center 2kb bin that tethers the two bins that make up a given pairing. To ensure we control for the well described genomic distance effect and background signal surrounding the center bin, we perform two normalizations for each submatrix. Following the original O/E formulation described for in-situ-Hi-C data, we divide each pixel by expected signal at that matching genome distance *d*, which describes the genomic distance between the two ends of the pixel in the matrix. To further normalize each center bin based on the background signal surrounding it, we define an edge score, which is mean pixel value of the 40 pixels forming the 1-pixel-wide outer perimeter of the 11×11 submatrix, inspired by the hiccups loop caller^53^. Application of these normalizations in total yield the following formula: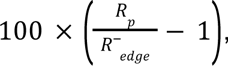 where 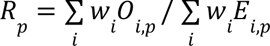 is the weighted o/e of pixel *p* pooled over pairs *i* (weight *w_i_* ; observed *O_i_*_,*p*_, the raw read count; expected *E_i_*_,*p*_= *e_c_*(*d*) *b_x_b_y_*, the SCALE expected contact at the pixel’s distance *d* on chromosome *c* times the SCALE normalization factors *b_x_* and *b_y_* of the pixel’s two bins, so that *O_i_*_,*p*_/*E_i_*_,*p*_ is the SCALE observed/expected) and *R*^-^*_edge_* is the edge score. This final formula yields a “dot score” for each metaloop. Aggregation of these loops yield metaloop plots, which show the contact patterns for each pairing category in total. Between strata matched enhancer-promoter and promoter-atac-only pairings, we also calculated E - A dot score of the enhancer-only dot score minus the ATAC-only dot score for a systematic comparison of contact frequencies between promoter-enhancer and promoter-ATAC-only pairings. To obtain 2.5%-97.5% confidence intervals, we drew active promoters with replacement over 1,000 bootstraps with fixed matching weights and quantified the E - A dot score in each bootstrap, with 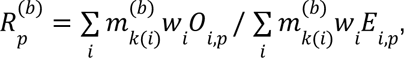 where 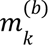 is the number of times promoter *k* was drawn in bootstrap *b* and *k*(*i*) is the promoter of pair *i*.

## Author Contributions

The ENCODE Functional Characterization Center generated the data used in this study. K-Y.K, D.S., J.Z, J.W.O., R.V., A.B., B.S., K.S., G.Y. performed analyses. K.S., K-Y.K., G.Y., T.E.R, wrote the manuscript. K.S. and G.Y. conceptualized and supervised the study. T.E.R., J.T.L., H.Y. and M.A.B funded and supervised the work in their labs.

## Acknowledgments

M.A.B, J.W.O and D.S were supported by NIH U01HG009380 and R01 HG012367. T.E.R., K.S., K-Y.K., A.B., R.V. were supported by NIH UM1HG009428. J.Z., J.T.L., H.Y. were supported by NIH UM1HG009393. G.G.Y was supported by NIH R35GM147698.

## Data Availability

All data is available through the ENCODE Project Portal (PMID: 41168159) and SCREEN (PMID: 41501460).

K562 datasets analysed in this study are available from the ENCODE portal under the accessions listed in Supplementary Table 15.

Tiling MPRA: ENCSR394HXI, ENCSR917SFD and ENCSR363XER

LentiMPRA: ENCSR382BVV

WHG-STARR-seq: ENCSR661FOW (RNA output) and ENCSR870PYS (DNA input)

ATAC-STARR-seq: ENCSR312UQM (RNA output) and ENCSR886XNQ (DNA input)

CRISPRi growth screen: ENCSR162HMH and ENCSR625TAF (control)

CRISPRi-HCR-FlowFISH:

ENCSR793WTM, ENCSR794SPV, ENCSR157WAN, ENCSR979QQN, ENCSR382ZJS, ENCSR968CIN, ENCSR630WLB, ENCSR278YTB, ENCSR917XEU, ENCSR564EPW, ENCSR449NJV, ENCSR459QNY, ENCSR759RSA, ENCSR009KPS, ENCSR321CEH, ENCSR940PYU, ENCSR408VHJ, ENCSR825SFH, ENCSR393VDD and ENCSR496MZF

The ENCODE-rE2G CRISPR benchmark is available at https://github.com/EngreitzLab/CRISPR_comparison.

K562 ChIP-seq datasets used in this study are listed in Supplementary Table 16.

Datasets used for looping analyses are listed in Supplementary Table 17.

## Code Availability

Code and analysis for reproducing the comparative analyses of K562 functional assays, including associated figures and tables, are available at https://github.com/ReddyLab/ENCODE_FCC_Paper

## References

1. Moore, J. E. et al. An expanded registry of candidate cis-regulatory elements. Nature 1–10 (2026) doi:10.1038/s41586-025-09909-9.

2. ENCODE Project Consortium. An integrated encyclopedia of DNA elements in the human genome. Nature 489, 57–74 (2012).

3. ENCODE Project Consortium. The Encyclopedia of DNA elements. bioRxivorg 2026.07.06.731365 (2026) doi:10.64898/2026.07.06.731365.

4. ENCODE Project Consortium et al. Expanded encyclopaedias of DNA elements in the human and mouse genomes. Nature 583, 699–710 (2020).

5. Melnikov, A. et al. Systematic dissection and optimization of inducible enhancers in human cells using a massively parallel reporter assay. Nat. Biotechnol. 30, 271–277 (2012).

6. Arnold, C. D. et al. Genome-wide quantitative enhancer activity maps identified by STARR-seq. Science 339, 1074–1077 (2013).

7. Fulco, C. P. et al. Activity-by-contact model of enhancer-promoter regulation from thousands of CRISPR perturbations. Nat. Genet. 51, 1664–1669 (2019).

8. Klann, T. S. et al. CRISPR–Cas9 epigenome editing enables high-throughput screening for functional regulatory elements in the human genome. Nat. Biotechnol. 35, 561 (2017).

9. Gilbert, L. A. et al. Genome-Scale CRISPR-Mediated Control of Gene Repression and Activation. Cell 159, 647–661 (2014).

10. Gilbert, L. A. et al. CRISPR-mediated modular RNA-guided regulation of transcription in eukaryotes. Cell 154, 442–451 (2013).

11. Agarwal, V. et al. Massively parallel characterization of transcriptional regulatory elements. Nature 639, 411–420 (2025).

12. Zhang, J. et al. Comprehensive evaluation of diverse massively parallel reporter assays to functionally characterize human enhancers genome-wide. Genome Biol. 26, 378 (2025).

13. Boytsov*, A. et al. Companion manuscript ENC4P11 (‘A Regulatory DNA Atlas of the Human Genome’) is in preparation.

14. Mannion, B. J. et al. Uncovering hidden enhancers through unbiased in vivo testing. Nat. Commun. 16, 7313 (2025).

15. Kosicki, M. et al. VISTA Enhancer browser: an updated database of tissue-specific developmental enhancers. Nucleic Acids Res. 53, D324–D330 (2025).

16. Muerdter, F. et al. Resolving systematic errors in widely used enhancer activity assays in human cells. Nat. Methods 15, 141–149 (2018).

17. Tewhey, R. et al. Direct identification of hundreds of expression-modulating variants using a multiplexed reporter assay. Cell 165, 1519–1529 (2016).

18. Siklenka, K. et al. Multi-enhancer regulatory hubs control Th17 cell identity. bioRxivorg 2026.04.02.715458 (2026) doi:10.64898/2026.04.02.715458.

19. Gaynor-Gillett, S. C. et al. A map of enhancer regions in primary human neural progenitor cells using capture STARR-seq. Genome Res. 35, 1887–1901 (2025).

20. Tippens, N. D. et al. Transcription imparts architecture, function and logic to enhancer units. Nat. Genet. 52, 1067–1075 (2020).

21. Klein, J. C. et al. A systematic evaluation of the design and context dependencies of massively parallel reporter assays. Nat. Methods 17, 1083–1091 (2020).

22. Reilly, S. K. et al. Direct characterization of cis-regulatory elements and functional dissection of complex genetic associations using HCR-FlowFISH. Nat. Genet. 53, 1166–1176 (2021).

23. Gosai, S. J. et al. Machine-guided design of cell-type-targeting cis-regulatory elements. Nature 634, 1211–1220 (2024).

24. Siraj, L. et al. Functional dissection of complex trait variants at single-nucleotide resolution. Nature 1–11 (2026) doi:10.1038/s41586-026-10121-6.

25. Kircher, M. et al. Saturation mutagenesis of twenty disease-associated regulatory elements at single base-pair resolution. Nat. Commun. 10, 3583 (2019).

26. Yao, D. et al. Multicenter integrated analysis of noncoding CRISPRi screens. Nat. Methods 21, 723–734 (2024).

27. Gschwind, A. R. et al. An encyclopedia of human enhancer-gene regulatory interactions. Nature 1–12 (2026) doi:10.1038/s41586-026-10781-4.

28. Gasperini, M. et al. A Genome-wide Framework for Mapping Gene Regulation via Cellular Genetic Screens. Cell 176, 377–390.e19 (2019).

29. Klann, T. S. et al. Genome-wide annotation of gene regulatory elements linked to cell fitness. bioRxiv 10.1101/2021.03.08.434470 (2021) doi:10.1101/2021.03.08.434470.

30. Yang, X. et al. Functional characterization of gene regulatory elements and neuropsychiatric disease-associated risk loci in iPSCs and iPSC-derived neurons. bioRxiv 2023.08.30.555359 (2023) doi:10.1101/2023.08.30.555359.

31. Tycko, J. et al. Mitigation of off-target toxicity in CRISPR-Cas9 screens for essential non-coding elements. Nat. Commun. 10, 4063 (2019).

32. Ren, X., et al. CRISPR tiling deletion screens reveal functional enhancers of neuropsychiatric risk genes and allelic compensation effects (ACE) on transcription. bioRxivorg (2024) doi:10.1101/2024.10.08.616922.

33. Chen, P. B. et al. Systematic discovery and functional dissection of enhancers needed for cancer cell fitness and proliferation. Cell Rep. 41, 111630 (2022).

34. Yao, D. et al. Multicenter integrated analysis of noncoding CRISPRi screens. Nat. Methods 21, 723–734 (2024).

35. Zhang, J. et al. Comprehensive evaluation of diverse massively parallel reporter assays to functionally characterize human enhancers genome-wide. bioRxiv 2025.03.25.645321 (2025) doi:10.1101/2025.03.25.645321.

36. Li, Q., Peterson, K. R., Fang, X. & Stamatoyannopoulos, G. Locus Control Regions. Blood 100, 3077–3086 (2002).

37. Hardison, R. C. Mechanisms of Globin Gene Regulation in Mammals. Annu. Rev. Genet. 59, 341–367 (2025).

38. Ghandi, M. et al. gkmSVM: an R package for gapped-kmer SVM. Bioinformatics 32, 2205–2207 (2016).

39. Ghandi, M., Mohammad-Noori, M. & Beer, M. A. Robust k-mer frequency estimation using gapped k-mers. J. Math. Biol. 69, 469–500 (2014).

40. Cheng, Y. et al. Erythroid GATA1 function revealed by genome-wide analysis of transcription factor occupancy, histone modifications, and mRNA expression. Genome Res. 19, 2172–2184 (2009).

41. Malu, K. et al. Cooperative activity of GABP with PU.1 or C/EBPε regulates Lamin B receptor gene expression, implicating their roles in granulocyte nuclear maturation. J. Immunol. 197, 910–922 (2016).

42. Zhou, Q. et al. ZNF143 mediates CTCF-bound promoter-enhancer loops required for murine hematopoietic stem and progenitor cell function. Nat. Commun. 12, 43 (2021).

43. Andrews, N. C. The NF-E2 transcription factor. Int. J. Biochem. Cell Biol. 30, 429–432 (1998).

44. Shivdasani, R. A. et al. Transcription factor NF-E2 is required for platelet formation independent of the actions of thrombopoietin/MGDF in megakaryocyte development. Cell 81, 695–704 (1995).

45. Batlle, E. et al. The transcription factor snail is a repressor of E-cadherin gene expression in epithelial tumour cells. Nat. Cell Biol. 2, 84–89 (2000).

46. Zweidler-Mckay, P. A., Grimes, H. L., Flubacher, M. M. & Tsichlis, P. N. Gfi-1 encodes a nuclear zinc finger protein that binds DNA and functions as a transcriptional repressor. Mol. Cell. Biol. 16, 4024–4034 (1996).

47. Liu, Y., Bernard, H. U. & Apt, D. NFI-B3, a novel transcriptional repressor of the nuclear factor I family, is generated by alternative RNA processing. J. Biol. Chem. 272, 10739–10745 (1997).

48. Deltour, S., Guerardel, C. & Leprince, D. Recruitment of SMRT/N-CoR-mSin3A-HDAC-repressing complexes is not a general mechanism for BTB/POZ transcriptional repressors: the case of HIC-1 and gammaFBP-B. Proc. Natl. Acad. Sci. U. S. A. 96, 14831–14836 (1999).

49. Ramaker, R. C. et al. Dissecting the regulatory activity and sequence content of loci with exceptional numbers of transcription factor associations. Genome Res. 30, 939–950 (2020).

50. Wang, J. et al. Sequence features and chromatin structure around the genomic regions bound by 119 human transcription factors. Genome Res. 22, 1798–1812 (2012).

51. Guo, Y. & Gifford, D. K. Modular combinatorial binding among human trans-acting factors reveals direct and indirect factor binding. BMC Genomics 18, 45 (2017).

52. Narita, T. et al. Disentangling the Architectural and Non-Architectural Functions of CTCF and Cohesin in Gene Regulation. Nat. Genet. 57, 3137–3151 (2025).

53. Rao, S. S. P. et al. A 3D map of the human genome at kilobase resolution reveals principles of chromatin looping. Cell 159, 1665–1680 (2014).

54. Luo, R. et al. Dynamic network-guided CRISPRi screen identifies CTCF-loop-constrained nonlinear enhancer gene regulatory activity during cell state transitions. Nat. Genet. 55, 1336–1346 (2023).

55. Zuin, J. et al. Nonlinear control of transcription through enhancer-promoter interactions. Nature 604, 571–577 (2022).

56. Inoue, F. et al. A systematic comparison reveals substantial differences in chromosomal versus episomal encoding of enhancer activity. Genome Res. 27, 38–52 (2017).

57. Ordoñez, R. et al. Genomic context sensitizes regulatory elements to genetic disruption. Mol. Cell 84, 1842–1854.e7 (2024).

58. Companion manuscript ENC4P10 (‘An Atlas Of Nuclear Architecture Resolves Element-to-element Chromatin Loops In Over 60 Human Tissues’) is in preparation.

59. Kim, Y.-S. et al. Correcting Signal Biases and Detecting Regulatory Elements in STARR-Seq Data. Genome Res. 31, 877–889 (2021).

60. Lee, D. et al. STARRPeaker: uniform processing and accurate identification of STARR-seq active regions. Genome Biol. 21, 298 (2020).

61. Fiaux, P. C., Chen, H. V., Chen, P. B., Chen, A. R. & McVicker, G. Discovering functional sequences with RELICS, an analysis method for CRISPR screens. PLoS Comput. Biol. 16, e1008194 (2020).

62. Corces, M. R. et al. An improved ATAC-seq protocol reduces background and enables interrogation of frozen tissues. Nat. Methods 14, 959–962 (2017).

63. Zeileis, A., Köll, S. & Graham, N. Various Versatile Variances: An Object-Oriented Implementation of Clustered Covariances in \emphR. J. Stat. Softw. 95, (2020).

64. Shigaki, D. et al. Integration of multiple epigenomic marks improves prediction of variant impact in saturation mutagenesis reporter assay. Hum. Mutat. 40, 1280–1291 (2019).

65. Beer, M. A. Predicting enhancer activity and variant impact using gkm-SVM. Hum. Mutat. 38, 1251–1258 (2017).

66. Beer, M. A., Shigaki, D. & Huangfu, D. Enhancer predictions and genome-wide regulatory circuits. Annu. Rev. Genomics Hum. Genet. 21, 37–54 (2020).

67. Kreimer, A. et al. Predicting gene expression in massively parallel reporter assays: A comparative study. Hum. Mutat. 38, 1240–1250 (2017).

68. McInnes, L., Healy, J., Saul, N. & Großberger, L. UMAP: Uniform Manifold Approximation and Projection. J. Open Source Softw. 3, 861 (2018).

69. Levine, J. H. et al. Data-Driven Phenotypic Dissection of AML Reveals Progenitor-like Cells That Correlate with Prognosis. Cell 162, 184–197 (2015).

70. Davis, E. S. et al. matchRanges: Generating Null Hypothesis Genomic Ranges via Covariate-Matched Sampling. Bioinformatics 39, btad197 (2023).

71. Uhlén, M. et al. Proteomics. Tissue-based map of the human proteome. Science 347, 1260419 (2015).

